# Acquired resistance to DNA-binding synthetic ecteinascidin anticancer agents reveals cell identity as a gatekeeper of drug efflux

**DOI:** 10.64898/2026.11.26.769451

**Authors:** Clara Maréchal, Julian Obid, Maguelone Nogaret, Clara Capelli, Anthony Hannus, Philippe Catez, María José Guillén, Pablo Avilés, Marcelo Lima Ribeiro, Carmen Cuevas, Max Cigrang, Frédéric Coin

## Abstract

Synthetic ecteinascidins, including FDA-approved lurbinectedin, are chromatin-targeting anticancer agents that suppress oncogenic transcription and induce DNA double-strand breaks, yet the mechanisms limiting durable responses remain undefined. Here, we generated the first acquired-resistance models to lurbinectedin, together with two newly developed synthetic ecteinascidins, by chronically exposing melanoma cells spanning distinct differentiation states to escalating drug concentrations. Acquired resistance emerged only from cells displaying an undifferentiated, mesenchymal-like state. Resistant cells overexpressed the efflux pump ABCB1 through focal amplification and AP-1/TEAD-driven transcription and stabilized it through the AP-1/TEAD targets CD44 and PIM1. In contrast, differentiated cells failed to sustain functional ABCB1, in part through FBXO21-dependent degradation, and remained drug-sensitive even when ABCB1 was ectopically expressed. ABCB1 was sufficient to confer resistance across permissive cancer models. While ABCB1- high doxorubicin-resistant colorectal tumours displayed cross-resistance to synthetic ecteinascidins in vivo, genetic or pharmacological inhibition of ABCB1 or its regulators restored ecteinascidin sensitivity. Thus, our work demonstrates that the transcriptional program defining the undifferentiated state builds and protects the machinery required for drug efflux, revealing cell identity as a gatekeeper of ABCB1-mediated resistance. Ultimately, it defines a druggable AP-1/TEAD–CD44/PIM1–ABCB1 axis and provides a rationale for evaluating ABCB1 as a biomarker to guide ecteinascidin therapy.

## Introduction

Synthetic ecteinascidins are rationally engineered analogs of the marine natural product trabectedin, developed to enhance potency and pharmacokinetics while preserving a mechanism distinct from conventional cytotoxics (Le et al., 2015; Gadducci and Cosio, 2022; Povo-Retana et al., 2024). Rather than acting as generic DNA-damaging agents, they bind covalently within the minor groove of CG-rich DNA in open chromatin (Darrière et al., 2026), concentrating at the promoters of highly transcribed oncogenes, where they stall transcriptionally engaged RNA polymerase II to collapse oncogenic transcription (Santamaría Nuñez et al., 2016; Cigrang et al., 2025). The resulting transcription-blocking adducts are incised by the nucleotide-excision-repair endonuclease XPF–ERCC1, ultimately generating DNA double-strand breaks that culminate in apoptosis (Santamaría Nuñez et al., 2016; Costanzo et al., 2022).

Lurbinectedin, the first synthetic ecteinascidin approved for clinical use, received accelerated FDA approval in 2020 as second-line treatment for relapsed small cell lung cancer (SCLC) following platinum-based therapy, representing the first new agent for relapsed SCLC in over two decades (Trigo et al., 2020; Manzo et al., 2022). Combination regimens are actively being evaluated in Phase III trials (Aix et al., 2023; Calles et al., 2025b), and the FDA recently approved lurbinectedin plus immunotherapy as first-line maintenance therapy for extensive-stage SCLC (Paz-Ares et al., 2025). Recently, we demonstrated the preclinical efficacy of lurbinectedin and two additional synthetic ecteinascidins, ecubectedin and PM54, in melanoma models resistant to both targeted therapies and immune checkpoint inhibitors (Cigrang et al., 2025). Consistently, melanoma emerged as one of the tumour types most responsive to synthetic ecteinascidins across large preclinical panels (Martínez Diez et al., 2026). These promising results have spurred ongoing clinical trials of synthetic ecteinascidins in diverse malignancies, including mesothelioma, breast cancer, and melanoma (Metaxas et al., 2020; Boni et al., 2022; Calles et al., 2025a).

Despite these advances, the durability of response to synthetic ecteinascidins remains limited (Trigo et al., 2020), underscoring the urgent need to anticipate and study resistance mechanisms. To date, no models of acquired resistance to synthetic ecteinascidins have been established *in vitro* or *in vivo* in any cancer type, leaving the molecular basis of resistance unresolved and precluding any rational strategy to overcome therapeutic failure.

Among solid tumours, melanoma stands out as a paradigm of non-genetic heterogeneity. Single-cell transcriptomic analyses of patient lesions have resolved a spectrum of differentiation states that coexist within a single lesion and can be traversed bidirectionally (Tirosh et al., 2016; Tsoi et al., 2018; Rambow et al., 2018). While melanocytic melanoma cells are differentiated, highly proliferative and generally drug-sensitive, therapeutic stress induces phenotype switching towards undifferentiated/mesenchymal-like populations that seed relapse and display broad chemoresistance and immune evasion (Hoek et al., 2008; Konieczkowski et al., 2014; Müller et al., 2014). These transitions are governed by lineage-specific transcription factors MITF/SOX10/PAX3 in the melanocytic state, and by AP-1/TEAD-driven programs in the undifferentiated state (Verfaillie et al., 2015; Wouters et al., 2020; Jalil et al., 2024). *In vivo,* undifferentiated populations emerge under both immune and targeted therapy and precede relapse (Landsberg et al., 2012; Rambow et al., 2018; Marin-Bejar et al., 2021), making melanoma a uniquely informative model in which to dissect how cell state dictates drug response. Although acquired resistance in melanoma is widely attributed to phenotype switching, whether differentiation actively opposes resistance, and which exact drug tolerance mechanisms dedifferentiation renders accessible, remain unresolved.

Here, by chronically challenging melanoma cells spanning the differentiation spectrum, we establish the first models of acquired resistance to synthetic ecteinascidins and find that resistance is gated by cell state. Only undifferentiated cells acquire stable, cross-resistant phenotypes, through convergent upregulation of ABCB1 by focal amplification and AP- 1/TEAD-driven transcription, reinforced by CD44- and PIM1-dependent stabilization of the transporter. Differentiated cells, lacking these inputs, instead route ABCB1 to FBXO21-mediated proteasomal degradation and cannot acquire resistance even when the transporter is enforced. ABCB1 activity abolishes ecteinascidin genomic binding, oncogene repression, and DNA damage across melanoma, SCLC, and colorectal models, and is reversible by inhibiting ABCB1 or its regulators AP-1/TEAD, CD44, and PIM1. Finally, using doxorubicin-resistant colorectal cancer cells, we show that ABCB1 upregulation drives cross-resistance to synthetic ecteinascidins *in vivo*, while genetic or pharmacological inhibition of ABCB1 restores ecteinascidin sensitivity, further establishing ABCB1 as a central determinant of resistance across cancer types. Together, these findings recast efflux-mediated resistance not as a generic pump phenotype but as a transcriptional cell-state program that licenses ABCB1, defining a targetable AP-1/TEAD–CD44/PIM1–ABCB1 axis and a biomarker-guided rationale to protect the durability of ecteinascidin-based therapy.

## Results

### Establishment of melanoma cells with acquired resistance to synthetic ecteinascidins

Although the synthetic ecteinascidin lurbinectedin is clinically approved for treating patients with SCLC, previous attempts to establish lurbinectedin-resistant SCLC cell lines have consistently failed. Given our recent work showing the high cytotoxic impact of synthetic ecteinascidins on melanoma cells, irrespective of their cellular phenotype, but also the well-documented propensity of melanoma cells to develop therapeutic resistance through cellular plasticity (Arozarena and Wellbrock, 2019; Rambow et al., 2019; Berico et al., 2021; Rubanov et al., 2022), we aimed to establish synthetic ecteinascidin-resistant cell lines using these cellular models. We chronically exposed three differentiated/melanocytic melanoma cell lines (SK-MEL-28, 501mel, IGR37), one differentiated/melanocytic patient-derived cell culture (MM074) and two undifferentiated/mesenchymal-like melanoma patient-derived cell cultures (MM099, MM029) to gradually increasing doses of lurbinectedin, ecubectedin, or PM54. Initial drug concentrations were set at one-third of their respective IC_50_ values (Cigrang et al., 2025) (**Figure 1a**).

**Figure 1:**
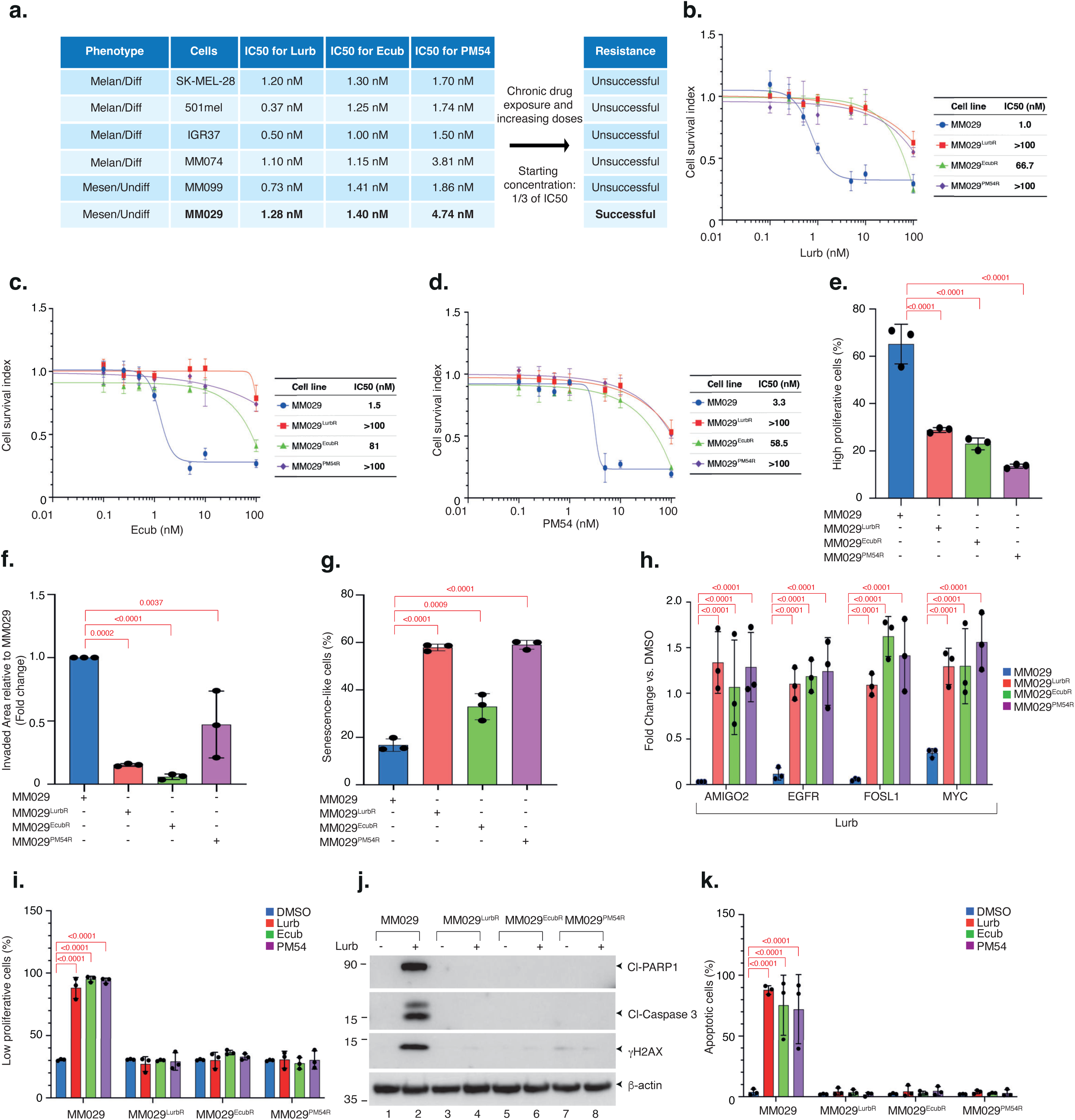
Generation of undifferentiated melanoma cells resistant to synthetic ecteinascidins. a. Four melanocytic/differentiated and two mesenchymal-like/undifferentiated melanoma cell types were chronically exposed to escalating concentrations of lurbinectedin (Lurb), ecubectedin (Ecub), or PM54. Relative melanocytic differentiation levels and baseline IC_50_ values, previously determined in Cigrang et al. (2025), are shown. Initial treatment concentrations were set at one-third of the baseline IC_50_ values. Drug resistance, defined as sustained cell proliferation at 10×IC_50_, was achieved only in mesenchymal-like MM029 cells. b-d. Dose–response curves for MM029, MM029^LurbR^, MM029^EcubR^, and MM029^PM54R^ cells treated for 72 h with increasing concentrations of lurbinectedin (b), ecubectedin (c), or PM54 (d). Viability is shown relative to DMSO-treated controls; IC_50_ values are indicated. Data represent mean ± SD of three biological replicates. e. Cell proliferation was assessed by CellTrace staining (72 h). Populations with low CellTrace signal (indicating higher proliferation) were quantified by flow cytometry. Data represent mean ± SD of three biological replicates; P-values were calculated via one-way ANOVA with Dunnett’s multiple comparisons test (vs. MM029). f. Invasion was quantified using Boyden chamber assays. Surface coverage index is represented as mean ± SD for three biological replicates; P-values were calculated via one-way ANOVA with Dunnett’s multiple comparisons test (vs. MM029). g. Senescence was quantified by C4,FDG staining and flow cytometry. High C4,FDG signal denotes increased senescence-associated β-galactosidase activity. Data represent mean ± SD of three biological replicates; P-values were calculated via one-way ANOVA with Dunnett’s multiple comparisons test (vs. MM029). h. RT-qPCR analysis for AMIGO2, EGFR, FOSL1, and MYC in MM029 and resistant derivative cells treated with DMSO or lurbinectedin (5 nM, 24 h). Results are shown as expression fold changes of lurbinectedin-treated versus DMSO-treated cells. Expression normalized to 18S. Data represent mean ± SD of three biological replicates; P-values were calculated via one-way ANOVA with Dunnett’s multiple comparisons test (vs. MM029). i. Cell proliferation was assessed by CellTrace staining in the indicated cells and treatments (72 h, 1×IC_50_ of MM029). Populations with high CellTrace signal (indicating lower proliferation rates) were quantified by flow cytometry. Data represent mean ± SD of three biological replicates; P-values were calculated via one-way ANOVA with Dunnett’s multiple comparisons test (vs. DMSO). j. Immunoblot analysis of the indicated proteins from cells treated with lurbinectedin (5 nM, 24 h) or DMSO control. Molecular weights (kDa) are shown. Source data are available. k. Apoptosis was assessed by Annexin V staining in the indicated cells and treatments (72 h, 1×IC_50_ of MM029) and quantified by flow cytometry. Data represent mean ± SD of three biological replicates; P-values were calculated via one-way ANOVA with Dunnett’s multiple comparisons test (vs. DMSO).

Five out of the six melanoma cell types failed to survive the treatments beyond a few weeks, and repeated attempts did not yield resistant cells. However, a subset of undifferentiated/mesenchymal-like MM029 cells gradually acquired tolerance to the drugs. Resistance, defined as sustained cell proliferation in drug concentrations at least 10-fold higher than the initial IC_50_ values, was achieved after 6 to 8 months of chronic exposure. Ultimately, we independently established three synthetic ecteinascidin-resistant MM029 cell lines, designated as MM029^LurbR^, MM029^EcubR^, and MM029^PM54R^. Subsequent IC_50_ measurements indicated that these cells exhibited approximately 30-fold to more than 100-fold increased resistance to their respective drugs compared to the parental, drug-naive MM029 cell line (**Figures 1b-d and Supplemental Table 1**). Strikingly, all three resistant lines displayed significant cross-resistance (**Figures 1b-d and Supplemental Table 1**), and the acquisition of resistance was accompanied phenotypically by decreased proliferation rates (**Figure 1e**), reduced invasive capacities (**Figure 1f**), and senescence-like features (**Figure 1g**) for the three cell lines.

Our previous work demonstrated that synthetic ecteinascidins exert cytotoxic effects primarily by downregulating critical oncogenes and by inducing DNA double-strand breaks, culminating in apoptosis (Cigrang et al., 2025). Notably, treatment of the newly generated resistant cells with lurbinectedin no longer reduced the expression of oncogenes such as *AMIGO2, EGFR, FOSL1* or *MYC (***Figure 1h)**, and no longer induced any cytostatic effect (**Figure 1i**), in stark contrast to parental MM029 cells. Immunoblot and flow cytometry analysis revealed that markers of DNA double-strand breaks (γH2AX) and apoptosis (cleaved Caspase-3, cleaved PARP1 and Annexin V) were no longer induced following drug treatment in ecteinascidin-resistant cells **(Figure 1j-k).** Conversely, drug-sensitive MM029 cells exhibited pronounced induction of apoptotic cell death and DNA damage markers.

Collectively, these findings demonstrate that resistant cells exhibit a loss of both the transcriptional repression and the DNA-damaging effects that are characteristic of these compounds. Furthermore, the observed cross-resistance suggests a common underlying mechanism across the three synthetic ecteinascidins.

### Acquired resistance to synthetic ecteinascidins is associated with transcriptional reprogramming in melanoma cells

To investigate the molecular mechanisms underlying the acquired resistance to synthetic ecteinascidins, we performed bulk RNA sequencing (RNA-seq) on the three independent ecteinascidin-resistant cells. We observed substantial gene expression changes in all three cell lines, with hundreds of genes significantly up- or downregulated compared to parental MM029 cells **(Figures 2a-c and Supplemental Table 2)**. Although the transcriptional alterations varied considerably among the individual resistant cell lines (**Supplemental Figure 1a**), we identified two distinct sets of commonly deregulated genes. Specifically, 244 genes were commonly upregulated and 678 genes commonly downregulated in MM029^LurbR^, MM029^EcubR^, and MM029^PM54R^ cells **(Figure 2d and Supplemental Figure 1b)**. Gene Ontology analysis of the commonly upregulated genes returned only weakly enriched and functionally heterogeneous terms (FDR 0.03 to 0.05), and Gene Set Enrichment Analysis identified no significantly positively correlated hallmark gene sets **(Supplemental Figures 1c and 1e**). However, among the commonly downregulated genes, we unexpectedly observed significant enrichments for gene sets associated with neuronal development/differentiation, cell migration, and epithelial-to-mesenchymal transition **(Supplemental Figures 1d-e**). Examining well-characterized melanoma cell-state signatures (Rambow et al., 2018; Pozniak et al., 2024), we observed reduced expression of a subset of neural crest stem cell (NCSC) and invasive/mesenchymal markers in resistant cells, without a switch toward a differentiated state (**Supplemental Figure 1f-g**). Melanoma cells exhibiting an undifferentiated/mesenchymal-like phenotype, such as MM029 cells, typically emerge during therapy and have been shown to be the main drivers conferring resistance to MAPK inhibitors (MAPKi) and immune checkpoint inhibitors (ICI) (Rambow et al., 2019; Pozniak et al., 2024). However, while remaining clearly undifferentiated, the MM029 cells resistant to synthetic ecteinascidins downregulated a subset of mesenchymal and invasion genes associated with this state, including genes previously implicated in ICI resistance (Hugo et al., 2015, 2016) (**Supplemental Figure 1h**). Concordantly, the ecteinascidin-resistant cells also exhibited reduced TIDE scores (a computational tool to model immune dysfunction and exclusion caused by cancer cells based on their transcriptome), thus predicting an enhanced sensitivity to ICIs compared to parental MM029 cells (Jiang et al., 2018) (**Supplemental Figure 1i**).

**Figure 2:**
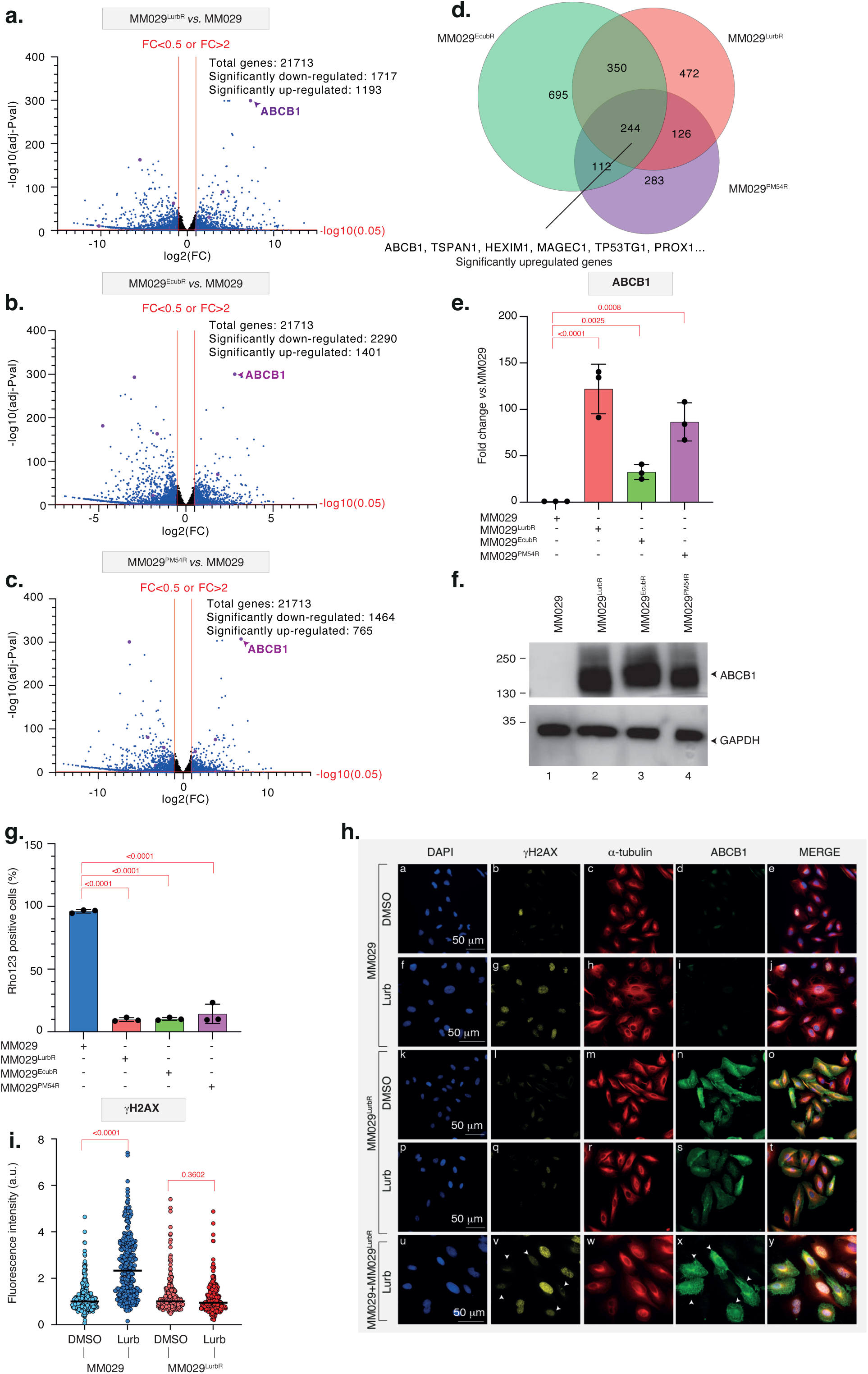
ABCB1 overexpression enhances efflux and reduces drug-induced DNA damage in resistant cells. a–c. Volcano plots displaying differentially expressed genes in MM029^LurbR^ (a), MM029^EcubR^ (b), and MM029^PM54R^ cells (c) compared to MM029 cells, from bulk RNA-seq analysis (n=2 biological replicates per condition). Genes with |log,(fold change)| > 1 and adjusted P < 0.05 were considered significant; numbers of significantly deregulated genes are indicated. d. Venn diagram illustrating the overlap of significantly upregulated genes among MM029^LurbR^, MM029^EcubR^, and MM029^PM54R^ cells compared to MM029 cells. e. RT-qPCR analysis showing ABCB1 expression in the indicated cells. Expression is 18S-normalized. Data represent mean ± SD of three biological replicates; P-values were calculated via one-way ANOVA with Dunnett’s multiple comparisons test (vs. MM029). f. Immunoblot of the indicated proteins in MM029 and resistant cells. Molecular weights (kDa) are shown. Source data are available. g. Efflux capacity was assessed by Rhodamine 123 staining and flow cytometry. Reduced Rhodamine 123 signal corresponds to higher efflux capacity. Data represent mean ± SD of three biological replicates; P-values were calculated via one-way ANOVA with Dunnett’s multiple comparisons test (vs. MM029). h. Representative immunofluorescence images of γH2AX, α-tubulin, and ABCB1 in MM029 and MM029^LurbR^ cells treated with either DMSO or lurbinectedin (10 nM, 8 h). Mixed-cell images (bottom panels) represent a 1:1 co-culture of MM029 and MM029^LurbR^ cells. i. Quantification of γH2AX intensity from (h). 200 nuclei per condition were analyzed across three biological replicates. Statistical analysis by one-way ANOVA with Dunnett’s multiple comparisons test.

In conclusion, acquired resistance to synthetic ecteinascidins is associated with substantial transcriptomic reprogramming in which MM029 cells remain undifferentiated but lose a subset of mesenchymal and invasion markers, accompanied by predicted reduced immune evasion and increased sensitivity to ICIs.

### ABCB1 is overexpressed in melanoma cells resistant to synthetic ecteinascidins

Upon analyzing the 244 commonly upregulated genes, we observed *ABCB1* consistently ranked as the most prominently overexpressed gene across all three resistant cell lines, with relative enrichments ranging approximately from 50-fold in MM029^EcubR^ cells to 160-fold in MM029^LurbR^ cells **(Figures 2a-d)**. *ABCB1*, also known as MDR1 or P-glycoprotein, encodes an ATP-dependent efflux pump with broad substrate specificity, transporting a wide range of hydrophobic compounds typically ranging from 200 to 1900 Daltons (Da) in molecular mass (Chufan et al., 2015; Kodan et al., 2021). Given their average mass of approximately 800 Da, lurbinectedin, ecubectedin, and PM54 could potentially serve as substrates for ABCB1. RT-qPCR and immunoblotting confirmed ABCB1 overexpression in resistant cells **(Figures 2e-f)**. Flow cytometry assays using fluorescent dye Rhodamine 123, an established ABCB1 substrate (Webb et al., 1996), revealed significantly enhanced cellular efflux capacities in all three synthetic ecteinascidin-resistant cell lines **(Figure 2g and Supplemental Figure 2a)**. Immunofluorescence assays further demonstrated an inverse correlation between ABCB1 expression and DNA double-strand break induction by synthetic ecteinascidins, as MM029^LurbR^ cells no longer exhibited increased γH2AX levels following lurbinectedin treatment **(Figures 2h-i)**. In 1:1 co-cultures of MM029 and MM029^LurbR^ cells treated in the same well, γH2AX induction was confined to ABCB1-negative cells and absent from ABCB1-positive neighbours (**Figure 2h, bottom panels**), showing that protection is cell-autonomous rather than a property of the conditioned medium.

Under drug-naive conditions, parental MM029 displayed a distinctly undifferentiated phenotype, as indicated by high SOX9 and AP-1 transcription factor protein levels (Verfaillie et al., 2015; Comandante-Lou et al., 2022), and already exhibited elevated ABCB1 levels compared to other melanoma cell lines tested for resistance development **(Supplemental Figures 2b-c)**. Accordingly, CUT&Tag profiling showed that the ABCB1 promoter adopted a more open and transcriptionally active chromatin configuration in MM029 than in differentiated 501mel cells (**Supplemental Figure 2d**). To situate this basal expression within the broader context of melanoma cell states, we analyzed publicly available single-cell RNA-seq of 10 melanoma cell cultures spanning the differentiated/melanocytic-to-undifferentiated/mesenchymal spectrum, including MM099 and MM029 (Wouters et al., 2020). Basal ABCB1 expression was largely confined to the undifferentiated/mesenchymal-like pole (**Supplemental Figure 2e-g**), with MM029 containing the largest fraction of ABCB1-expressing cells (**Supplemental Figure 2f-g**). Within MM029 cells, flow cytometry with the UIC2 antibody, which recognizes an extracellular epitope of ABCB1, revealed a discrete subpopulation carrying membrane-anchored ABCB1 that was essentially absent from the other melanoma models (**Supplemental Figure 2h**). In MM029^LurbR^ cells, by contrast, nearly all cells displayed surface ABCB1.

In conclusion, these results indicate that ABCB1 overexpression is a consistent feature across resistant cell lines, correlating with increased drug efflux activity and reduced susceptibility to drug-induced DNA damage. Additionally, a pre-existing, basal pool of ABCB1-expressing cells appears restricted to the undifferentiated state and might be necessary for the subsequent development of ecteinascidin resistance.

### ABCB1 inhibition resensitizes resistant cells to synthetic ecteinascidins through restoration of DNA binding

To functionally confirm that ABCB1 is involved in resistance to synthetic ecteinascidins, we first performed siRNA-mediated knockdown of ABCB1 in synthetic ecteinascidin-resistant cells (**Supplemental Figure 3a**). Loss of ABCB1 expression led to significant resensitization of MM029^LurbR^, MM029^EcubR^, and MM029^PM54R^ cells to all three drugs (**Supplemental Figure 3b–d, Supplemental Table 1**). Next, we assessed the effects of pharmacological ABCB1 inhibitors (ABCB1i) on resistant cells. Using Rhodamine 123 efflux assays, we determined the inhibitor concentrations necessary to effectively block efflux in resistant cells. A brief 4-hour treatment with tariquidar, a specific ABCB1 and ABCG2 inhibitor (Kannan et al., 2010), blocked Rhodamine efflux starting at 100 nM (**Supplemental Figure 3e**). Verapamil, a clinically available calcium channel blocker and nonspecific ABCB1 inhibitor (Wu et al., 2008), blocked efflux at concentrations starting from 100 µM (**Supplemental Figure 3f)**. Strikingly, treatment of resistant cells with these effective ABCB1 inhibitor concentrations fully restored sensitivity to synthetic ecteinascidins (**Figures 3a–f, Supplemental Table 1**), as evidenced by the total re-establishment of cytostatic (**Figure 3g**) and cytotoxic effects (**Figure 3h**).

**Figure 3:**
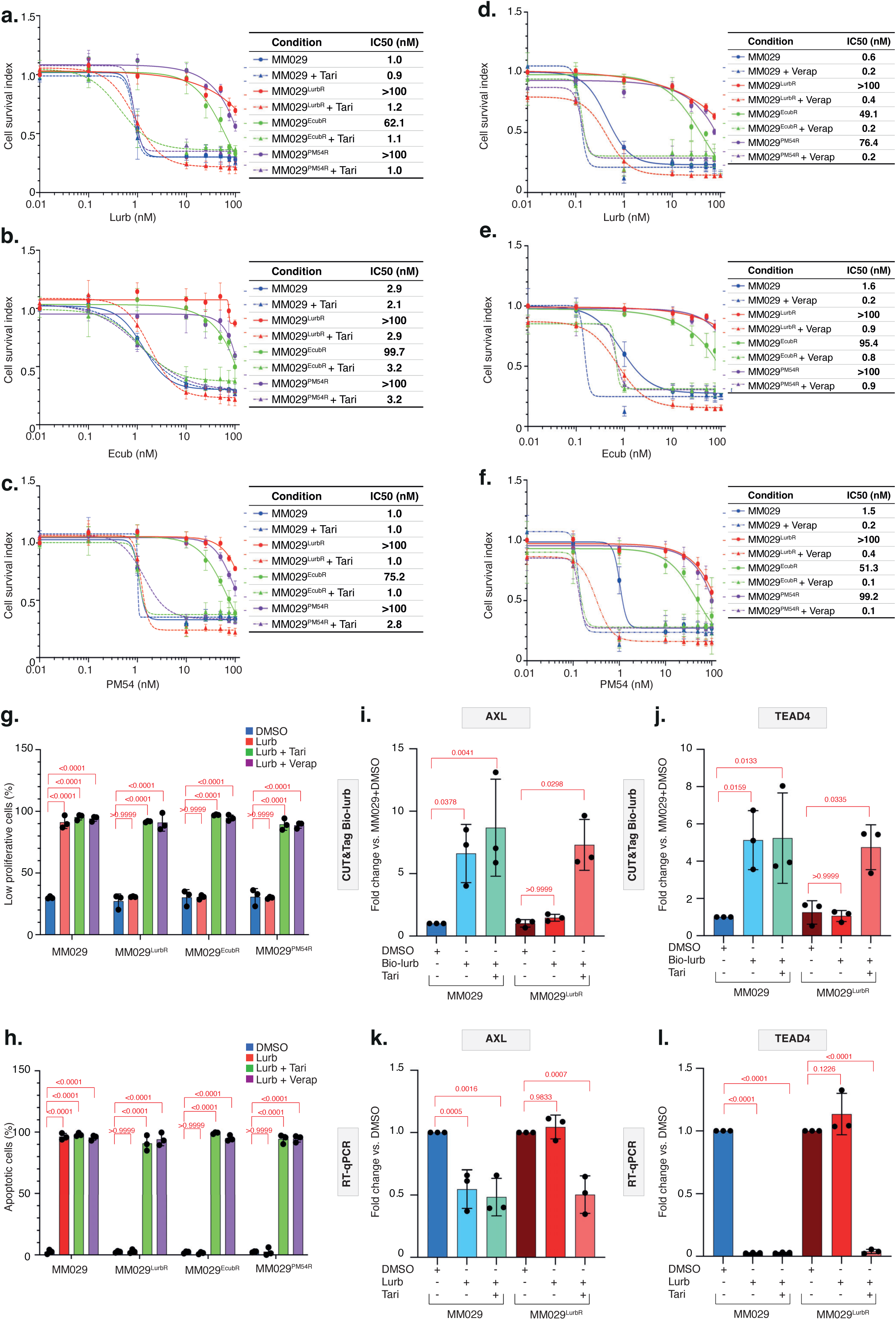
ABCB1 inhibition restores ecteinascidin binding and sensitivity. a–f. Dose–response curves for the indicated cells treated with lurbinectedin (a, d), ecubectedin (b, e), or PM54 (c, f) for 72 h, with or without 100 nM tariquidar (a–c) or 150 µM verapamil (d–f). Viability is shown relative to DMSO-treated controls; IC_50_ values are indicated. Data represent mean ± SD of three biological replicates. g-h. Flow cytometry assessment of cell proliferation (g) and apoptosis (h) by CellTrace and Annexin V staining, respectively, in the indicated cells and treatments (72 h, 1×IC_50_ of MM029), with or without 100 nM tariquidar or 150 µM verapamil. Data represent mean ± SD of three biological replicates; P-values were calculated via one-way ANOVA with Dunnett’s multiple comparisons test (vs. DMSO). i-j. MM029 and MM029^LurbR^ cells were incubated with either DMSO or biotinylated lurbinectedin (Bio-lurb; 30 nM, 6 h) ± tariquidar (100 nM). Enrichment of Bio-lurb at previously identified drug-binding sites in the *AXL* (i) and *TEAD4* (j) genes was assessed by CUT&Tag-qPCR. Data represent mean ± SD of three biological replicates; P-values were calculated via one-way ANOVA with Dunnett’s multiple comparisons test. k-l. RT-qPCR for AXL (k) and TEAD4 (l) expression in MM029 and MM029^LurbR^ cells treated with either DMSO or lurbinectedin (5 nM, 24 h) ± tariquidar (100 nM). Expression is 18S-normalized. Data shown as mean ± SD of three biological replicates; statistical analysis by one-way ANOVA with Dunnett’s multiple comparisons test.

Given these findings, we investigated whether ABCB1 inhibition enables synthetic ecteinascidins to re-enter the nucleus of resistant cells. Previously, by performing chemical mapping of biotinylated synthetic ecteinascidins, we identified their genomic binding sites in MM029 cells (Cigrang et al., 2025). Strong binding was detected at transcriptionally active regions, including cell state-specific marker genes such as *AXL* and *TEAD4* (**Supplemental Figures 3g-h**). CUT&Tag-qPCR assays confirmed the binding of biotinylated lurbinectedin (Bio-lurbinectedin) to these loci in MM029 cells (**Figures 3i–j**). In contrast, MM029^LurbR^ cells treated with Bio-lurbinectedin alone showed no significant genomic enrichment. However, co-treatment with tariquidar restored drug binding to levels comparable to those observed in MM029 cells. Correspondingly, co-treatment of MM029^LurbR^ cells with lurbinectedin and tariquidar reinstated the downregulation of these oncogenes (**Figures 3k–l**).

Collectively, these data indicate that ABCB1-mediated drug efflux is a major mechanism underlying resistance to synthetic ecteinascidins. Importantly, ABCB1 inhibition reversed this resistance, restoring drug accumulation, genomic binding, oncogene repression and subsequent apoptosis.

### ABCB1 overexpression drives resistance to synthetic ecteinascidins in different cancer cell types

To further elucidate the role of ABCB1 in the resistance to synthetic ecteinascidins, we performed lentiviral overexpression of ABCB1. MM029 cells infected with an ABCB1-encoding lentivirus (MM029^ABCB1^) exhibited an 1,800-fold increase in ABCB1 mRNA expression compared to MM029 or control mCherry-expressing cells (MM029^CTL^) **(Figure 4a)**. Immunoblot analysis confirmed ABCB1 overexpression at the protein level **(Figure 4b)**. MM029^ABCB1^ cells showed an approximately 12- to 22-fold increase in IC_50_ values for synthetic ecteinascidins relative to MM029 and MM029^CTL^ cells (**Figures 4c-e, Supplemental Table 1**). This represents a substantial but smaller shift than that of the fully resistant lines (approximately 30-fold to more than 100-fold), indicating that ABCB1 overexpression is sufficient to confer resistance while additional features of the resistant state further reinforce it. In line with a central role for ABCB1 in resistance to synthetic ecteinascidins, lurbinectedin treatment failed to induce γH2AX accumulation in all ABCB1-overexpressing cell lines (MM029^LurbR^, MM029^EcubR^, MM029^PM54R^, and MM029^ABCB1^), an effect that was restored by co-treatment with tariquidar **(Figure 4f)**. We also overexpressed ABCB1 in mesenchymal-like MM099 cells, which conferred 2- to 8-fold resistance **(Figures 4g-i, Supplemental Table 1**), indicating that other undifferentiated cells can support ABCB1-dependent tolerance. Considering the clinical use of lurbinectedin in SCLC patients, we performed in parallel lentivirus-mediated overexpression of ABCB1 in DMS53 SCLC cells (DMS53^ABCB1^) (**Figures 4j-k**). Once again, we observed that these cells exhibited reduced DNA damage induction (**Figure 4l**) and demonstrated approximately 10- to 20-fold increased resistance to synthetic ecteinascidin treatment (**Figure 4m**, **Supplemental Table 1**). Because lurbinectedin is administered to SCLC patients who have already received platinum-based chemotherapy, we examined whether ABCB1 is elevated in this setting. In a published cohort of 185 SCLC patients with matched transcriptomes and treatment annotation (Elloumi et al., 2026), *ABCB1* was significantly higher in tumours pre-treated with various chemotherapeutic agents than in treatment-naive tumours, with approximately 7-fold higher median expression in pre-treated groups (**Figure 4n**).

**Figure 4:**
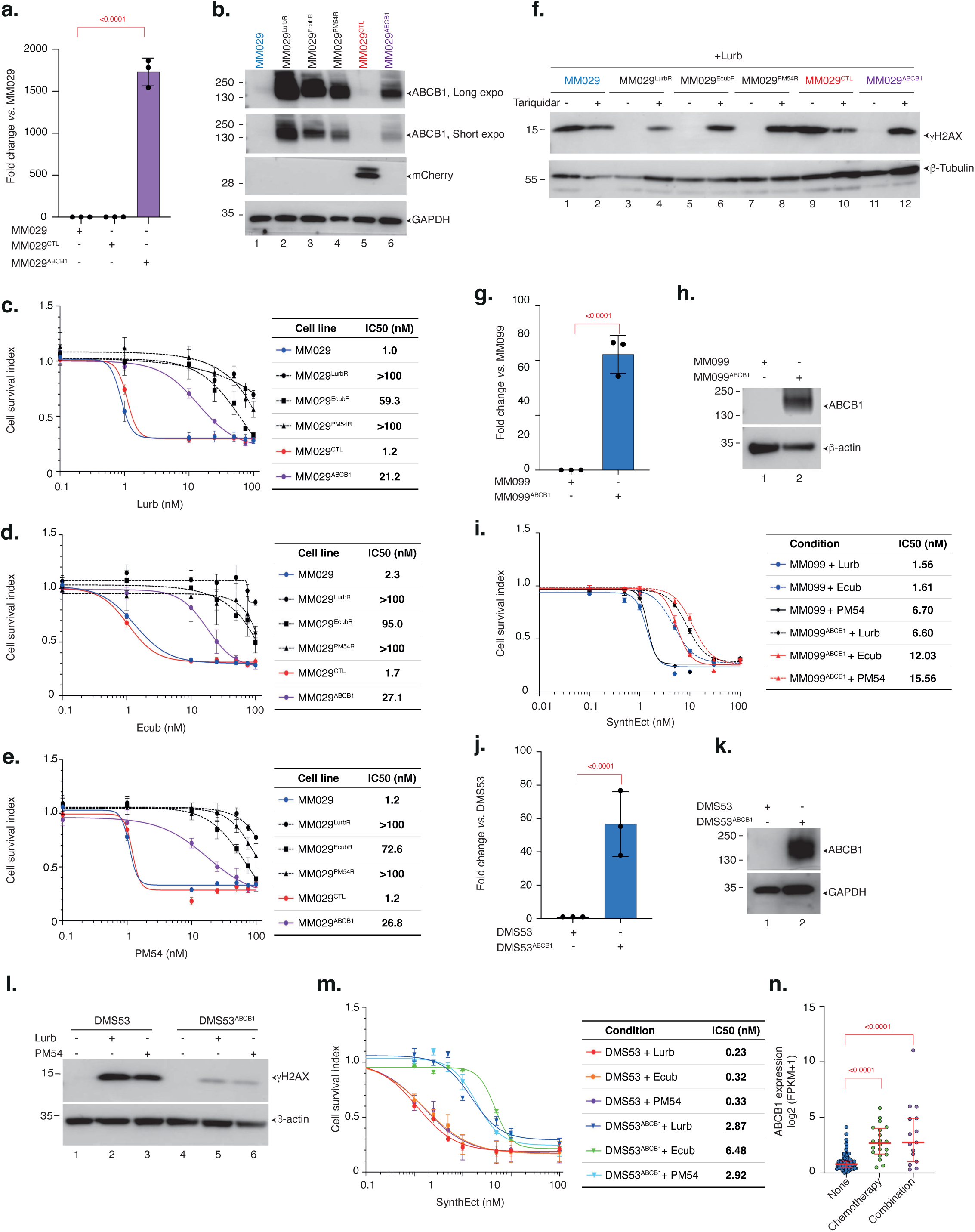
ABCB1 overexpression confers resistance in melanoma and SCLC models. a. RT-qPCR analysis for ABCB1 in MM029 cells transduced with mCherry control (MM029^CTL^) or ABCB1-expressing lentivirus (MM029^ABCB1^). Expression is 18S-normalized. Data shown as mean ± SD of three biological replicates; P-values were calculated via one-way ANOVA with Dunnett’s multiple comparisons test (vs. MM029). b. Immunoblot of the indicated proteins in MM029^CTL^, resistant cells, and MM029^ABCB1^ cells. Molecular weights (kDa) are shown. Source data are available. c–e. Dose–response curves for the indicated cells treated for 72 h with increasing concentrations of lurbinectedin (c), ecubectedin (d), or PM54 (e). Viability is shown relative to DMSO-treated controls; IC_50_ values are indicated. Data represent mean ± SD of three biological replicates. Lurbinectedin, ecubectedin and PM54 are collectively referred to as synthetic ecteinascidins (SynthEct). c. The indicated cells were treated with lurbinectedin (5 nM, 24 h) ± tariquidar (100 nM). Protein lysates were immunoblotted for the indicated proteins. Molecular weights (kDa) are shown. Source data are available. d. RT-qPCR analysis for ABCB1 in MM099 cells transduced with ABCB1-expressing lentivirus (MM099^ABCB1^) versus control MM099 cells. Expression is 18S-normalized. Data shown as mean ± SD of three biological replicates; P-values were calculated via unpaired *t*-test. e. Immunoblot of the indicated proteins in MM099 and MM099^ABCB1^ cells. Molecular weights (kDa) are shown. Source data are available. f. Dose–response curves for MM099 and MM099^ABCB1^ cells treated for 72 h with increasing concentrations of lurbinectedin, ecubectedin, or PM54. Viability is shown relative to DMSO-treated controls; IC_50_ values are indicated. Data represent mean ± SD of three biological replicates. g. RT-qPCR analysis for ABCB1 in DMS53 cells transduced with ABCB1-expressing lentivirus (DMS53^ABCB1^) versus control DMS53 cells. Expression is 18S-normalized. Data shown as mean ± SD of three biological replicates; P-values were calculated via unpaired *t*-test. h. Immunoblot of the indicated proteins in DMS53 and DMS53^ABCB1^ cells. Molecular weights (kDa) are shown. Source data are available. i. Immunoblot of the indicated proteins in DMS53 and DMS53^ABCB1^ cells treated with DMSO, lurbinectedin, or PM54 (5 nM, 24 h). Molecular weights (kDa) are shown. Source data are available. j. Dose–response curves for DMS53 and DMS53^ABCB1^ cells treated for 72 h with increasing concentrations of lurbinectedin, ecubectedin, or PM54. Viability is shown relative to DMSO-treated controls; IC_50_ values are indicated. Data represent mean ± SD of three biological replicates. k. *ABCB1* expression in 185 SCLC patients with matched RNA-seq and prior-treatment annotation, from the SCLC TumorMiner resource (Elloumi et al., 2026), grouped by prior systemic therapy. Each point represents one patient; horizontal bars indicate the median and interquartile range. Expression is shown as log,(FPKM + 1). P-values were calculated via Kruskal–Wallis test with Dunn’s multiple comparisons test (vs. treatment-naive).

Given the well-established role of ABCB1 in mediating cross-resistance to multiple chemotherapeutics, including doxorubicin (Yin et al., 2021; Adorni et al., 2023), we next examined whether acquisition of resistance to an unrelated drug could confer cross-resistance to synthetic ecteinascidins. Because melanoma and SCLC cells are intrinsically refractory to doxorubicin, we used the initially doxorubicin-sensitive colorectal carcinoma cell line LoVo and rendered it resistant through chronic drug exposure, generating LoVo^DoxoR^ cells (**Figure 5a**). Leveraging their high tumourigenic potential (especially compared to the extremely low tumourigenic capacity of mesenchymal-like melanoma models such as MM029), we established *in vivo* xenograft models with LoVo WT and LoVo^DoxoR^ cells. In LoVo WT tumours, treatment with lurbinectedin or PM54 significantly reduced tumour growth; in contrast, ecteinascidin treatment of LoVo^DoxoR^ xenografts was markedly less effective (**Figures 5b–c)**. In addition, the established ABCB1 substrate vinorelbine (Takara et al., 2002) also ceased to display anti-tumour activity in LoVo^DoxoR^ xenografts, suggesting the involvement of drug transporters in the resistance to doxorubicin. Indeed, LoVo^DoxoR^ cells exhibited robust ABCB1 overexpression at both the mRNA and protein levels (**Figures 5d–e**) and displayed increased cross-resistance to lurbinectedin, ecubectedin, and PM54 (**Figure 5f, Supplemental Table 1**). CRISPR-mediated knockout (**Supplemental Figure 4a)** and pharmacological inhibition of ABCB1 in LoVo^DoxoR^ cells significantly restored sensitivity to synthetic ecteinascidins (**Figures 5g-i, Supplemental Table 1**) and reinstated drug-induced DNA damage, as evidenced by γH2AX accumulation (**Figure 5j**). Of note, while tariquidar treatment and *ABCB1* knockout fully restored ecteinascidin sensitivity in LoVo^DoxoR^ cells (**Figures 5g-i**), doxorubicin sensitivity was only partially restored (**Supplemental Figure 4b, Supplemental Table 1**), suggesting that ABCB1 is the sole driver of ecteinascidin resistance in this model, whereas additional mechanisms contribute to doxorubicin resistance.

**Figure 5:**
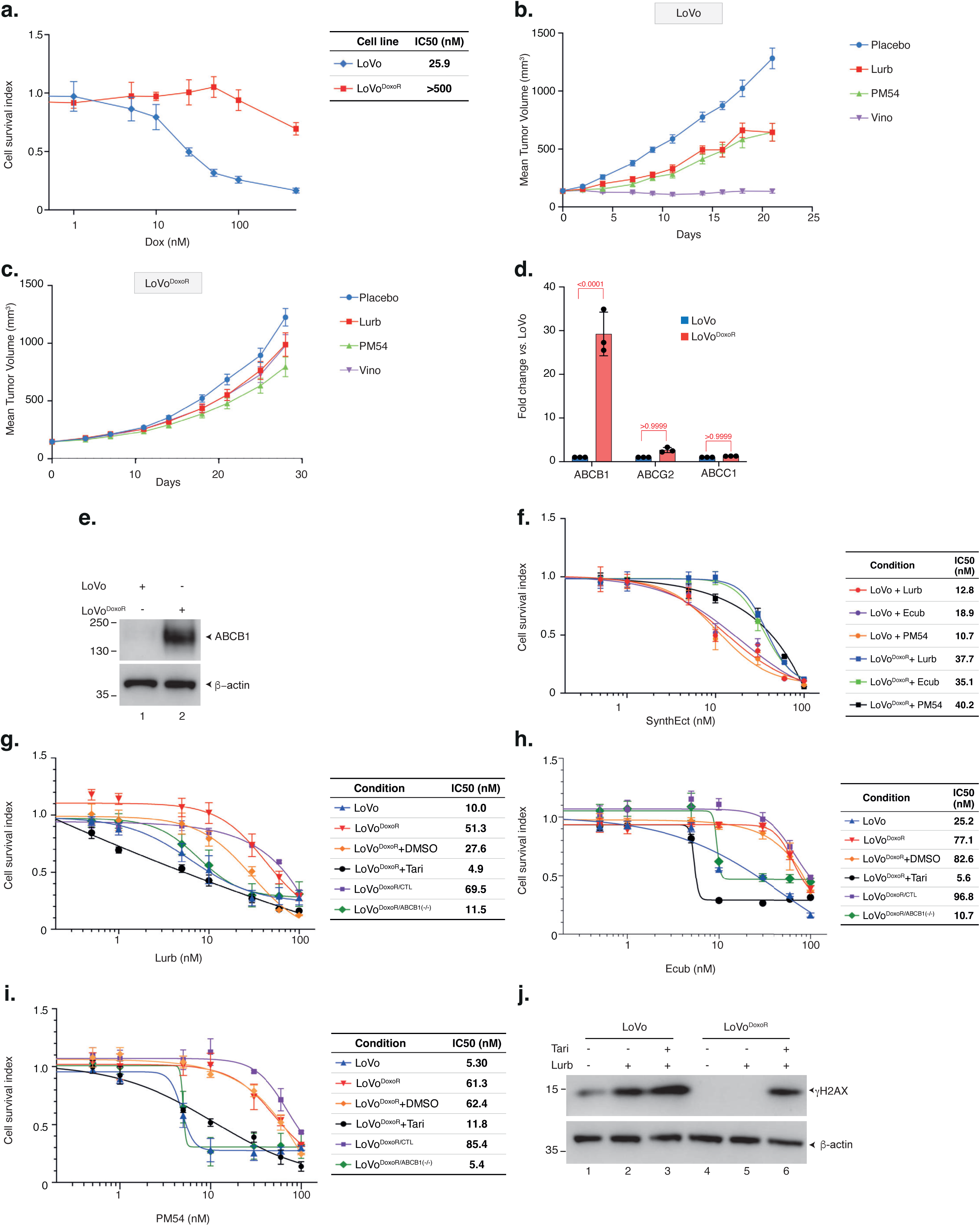
Doxorubicin resistance through ABCB1 upregulation confers cross-resistance to synthetic ecteinascidins. a. Dose–response curves for the indicated cells treated for 72 h with increasing concentrations of doxorubicin. Viability is shown relative to DMSO-treated controls; IC_50_ values are indicated. Data represent mean ± SD of three biological replicates. b, c. NSG mice bearing subcutaneous LoVo (b) or LoVo^DoxoR^ (c) xenografts were randomized once tumours reached 150 mm³ (*n* = 8 mice per group) and treated weekly via intravenous injection (days 0, 7, and 14) with placebo (saline solution), lurbinectedin (0.18 mg/kg), PM54 (1.2 mg/kg), or vinorelbine (Vino, 16 mg/kg). Tumour volume was measured 2–3 times per week and calculated as (*a* × *b*^2^)/2, where *a* and *b* denote the longest and shortest diameters, respectively. Data represent mean ± SEM. d. RT-qPCR analysis for ABCB1 and other ABC transporters in LoVo^DoxoR^ versus control LoVo cells. Expression is 18S-normalized. Data shown as mean ± SD of three biological replicates; P-values were calculated via two-way ANOVA with Šídák’s multiple comparisons test. e. Immunoblot of the indicated proteins in LoVo and LoVo^DoxoR^ cells. Molecular weights (kDa) are shown. Source data are available. f. Dose–response curves for the indicated cells treated for 72 h with increasing concentrations of the indicated synthetic ecteinascidins. Viability is shown relative to DMSO-treated controls; IC_50_ values are indicated. Data represent mean ± SD of three biological replicates. g-i. Dose–response curves for the indicated cells treated with lurbinectedin (g), ecubectedin (h), or PM54 (i) in the presence of the ABCB1 inhibitor tariquidar or following ABCB1 knockout. LoVo^DoxoR^ cells were exposed to the respective synthetic ecteinascidins for 72 h with or without 100 nM tariquidar, or were transduced with non-targeting or ABCB1-targeting sgRNA. Viability is shown relative to DMSO-treated controls; IC_50_ values are indicated. Data represent mean ± SD of three biological replicates. j. Immunoblot of γH2AX and β-actin in LoVo and LoVo^DoxoR^ cells treated with lurbinectedin (5 nM, 24 h) ± tariquidar (100 nM). Molecular weights (kDa) are shown. Source data are available.

Collectively, these findings demonstrate that ABCB1 overexpression is sufficient to confer resistance to synthetic ecteinascidins across cancer types, including clinically relevant SCLC models, and that acquisition of resistance to other chemotherapeutics via ABCB1 upregulation can confer cross-resistance to synthetic ecteinascidins, which can be reversed with ABCB1 inhibitors.

### ABCB1 overexpression is mediated by focal amplification and AP-1/TEAD activity

We next sought to elucidate the molecular mechanisms driving ABCB1 overexpression in our resistant cellular models. Transcriptomic analysis revealed that resistant cells overexpressed multiple genes located within the 7q21.12 genomic region, which harbours *ABCB1* and other MDR-associated genes (**Figure 6a**). Chromosomal amplifications at this locus have been previously linked to drug resistance (Genovese et al., 2017). Consistent with this, copy number variation assays demonstrated a ∼30-fold increase in ABCB1 copy number in MM029^LurbR^ and MM029^PM54R^ cells, and an approximately 4-fold increase in MM029^EcubR^ cells compared to parental MM029 cells (**Figure 6b**).

**Figure 6:**
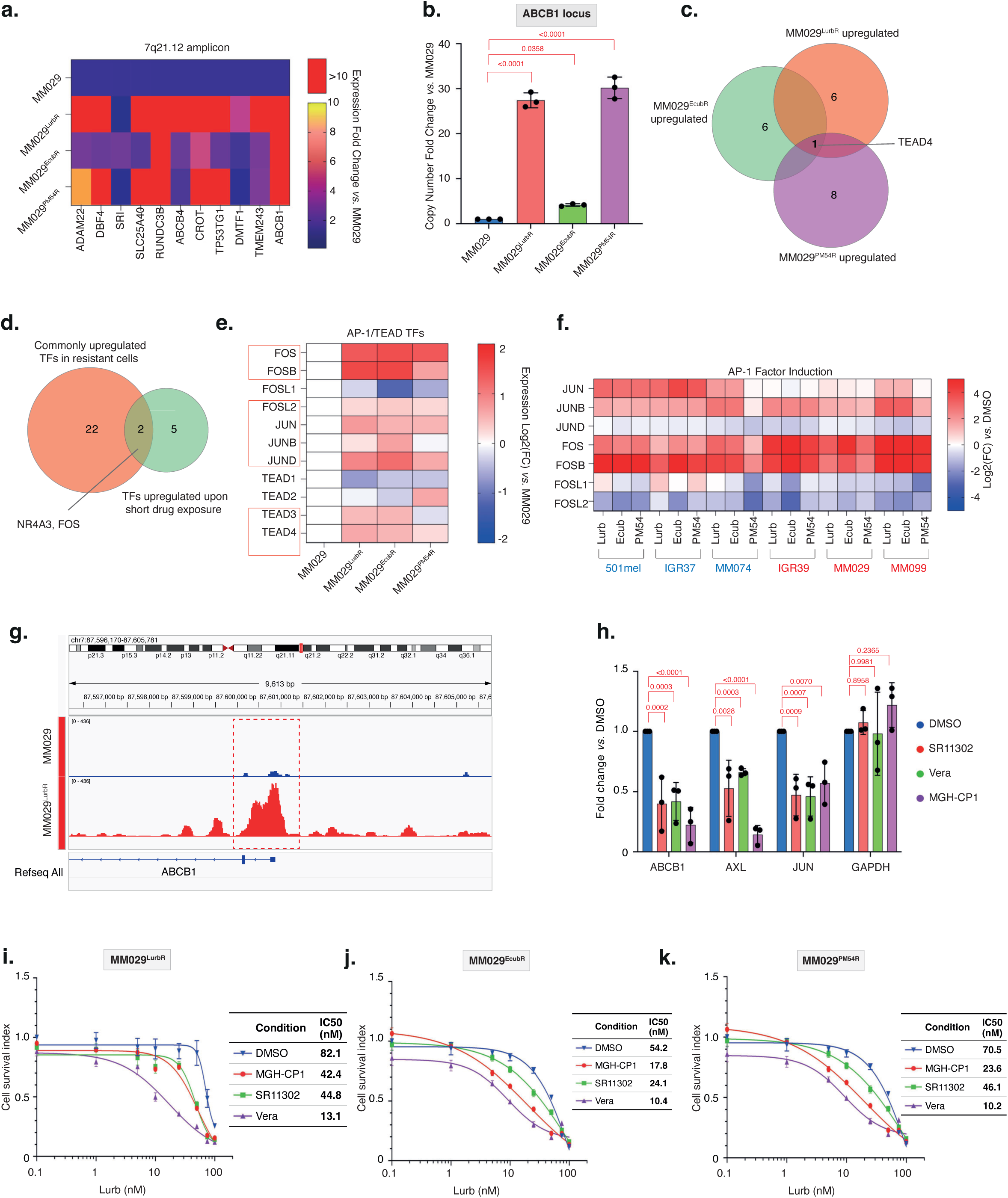
ABCB1 overexpression is driven by genomic amplification and AP-1/TEAD transcriptional activity. a. Heatmap of relative mRNA expression for genes within the 7q21.12 amplicon (harbouring ABCB1 and other MDR-related genes) in MM029 and resistant cells, as determined by RNA-seq. b. ABCB1 copy number variations assessed by qPCR with genomic DNA. Data represent mean ± SD of three biological replicates; *P*-values were calculated via one-way ANOVA with Dunnett’s multiple comparisons test (vs. MM029). c. Venn diagram showing TEAD4 as the only shared iRegulon-predicted master regulator of overexpressed genes in MM029^LurbR^, MM029^EcubR^, and MM029^PM54R^ cells. d. Overlap between transcription factors upregulated upon short drug exposure (Cigrang et al., 2025) and those constitutively upregulated in resistant cell lines. e. Heatmap depicting relative expression levels of indicated AP-1 and TEAD factors, shown as log2(Fold change) in resistant vs MM029 parental cells, as determined by RNA-seq. Highlighted genes are commonly and significantly upregulated (Adj. *P* < 0.05) in resistant cells. f. Heatmap depicting relative expression levels of indicated AP-1 factors, shown as log2(Fold change) in short-term ecteinascidin-treated cells (10×IC_50_, 8 h) vs DMSO-treated cells, as determined by RNA-seq in Cigrang et al., 2025. g. Gene track of JUN occupancy at the *ABCB1* promoter in MM029 and MM029^LurbR^ cells, as determined by CUT&Tag. h. RT-qPCR analysis for ABCB1, AXL, JUN, and GAPDH in MM029^LurbR^ cells treated for 72 h with inhibitors of AP-1 (10 µM for SR11302, 5 µM for veratramine) or TEAD (10 µM for MGH-CP1). Data represent mean ± SD of three biological replicates; *P*-values were calculated via one-way ANOVA with Dunnett’s multiple comparisons test (vs. DMSO). i–k. Dose-response curves for MM029^LurbR^ (i), MM029^EcubR^ (j), and MM029^PM54R^ (k) treated with increasing concentrations of lurbinectedin ± inhibitors of AP-1 (10 µM for SR11302, 5 µM for veratramine) or TEAD (10 µM for MGH-CP1). Viability is shown relative to DMSO-treated controls; IC_50_ values are indicated. Data represent mean ± SD of three biological replicates.

Gene amplification events alone were unlikely to fully account for the extensive transcriptional rewiring and degree of ABCB1 upregulation, suggesting the involvement of additional regulatory mechanisms. To explore this, we performed regulon analysis of differentially expressed genes between resistant and sensitive cells. iRegulon analysis (Janky et al., 2014) identified TEAD4 as a candidate transcriptional regulator driving resistance (**Figure 6c**). TEAD factors have been previously implicated in melanoma cell state regulation through cooperation with AP-1, both playing key roles in undifferentiated melanoma cells (Verfaillie et al., 2015; Mauduit et al., 2021; Comandante-Lou et al., 2022). Fittingly, when comparing the transcription factors commonly upregulated in resistant cells with those upregulated in parental MM029 cells upon short drug exposures (Cigrang et al., 2025), the AP-1 factor FOS was identified **(Figure 6d)**. We subsequently confirmed that various AP-1 and TEAD transcription factors were upregulated in drug-resistant cells **(Figure 6e)**, and RNA-seq data revealed AP-1 factor induction upon short drug treatments to be a common phenomenon across melanoma cells (**Figure 6f**).

CUT&Tag assays demonstrated that the AP-1 factor JUN was heavily enriched at the *ABCB1* gene in MM029^LurbR^ cells, suggesting a regulatory role (**Figure 6g**). Consistent with these observations, treatment of synthetic ecteinascidin-resistant cells with the AP-1 inhibitors SR11302 and veratramine, as well as the TEAD inhibitor MGH-CP1, resulted in the downregulation of *ABCB1* expression (**Figure 6h**). This was accompanied by the specific reduced expression of established AP-1/TEAD target genes, including *AXL* and *JUN*. Co-treatment with AP-1 or TEAD inhibitors partly restored sensitivity of resistant cells to lurbinectedin (**Figures 6i-k, Supplemental Table 1**).

Together, these findings demonstrate that ABCB1 overexpression in ecteinascidin-resistant melanoma cells results from the combined effects of focal genomic amplifications and transcriptional activation by AP-1 and TEAD factors, which cooperatively sustain the drug-resistant phenotype.

### Differentiated melanoma cells degrade ABCB1 in a FBXO21-dependent manner

Because differentiated/melanocytic melanoma cells failed to develop resistance to synthetic ecteinascidins, we next investigated the molecular basis for their inability to develop drug insensitivity. Melanocytic IGR37 and SK-MEL-28 melanoma cells were transduced with an ABCB1-encoding lentivirus (IGR37^ABCB1^ and SK-MEL-28^ABCB1^). Although ABCB1 mRNA levels were upregulated in both cell lines (**Figure 7a**), ABCB1 protein expression remained undetectable (**Figure 7b**). Treatment with the proteasome inhibitor MG132 restored ABCB1 protein accumulation in IGR37^ABCB1^ and SK-MEL-28^ABCB1^ cells (**Figure 7c**), whereas MG132 had no effect in undifferentiated/mesenchymal-like MM029^ABCB1^ cells (**Figure 7d**). Consistently, immunoprecipitation analysis revealed robust ABCB1 ubiquitination in SK-MEL-28^ABCB1^ cells (**Figure 7e**), indicating that melanocytic melanoma cells target ABCB1 for proteasomal degradation.

**Figure 7:**
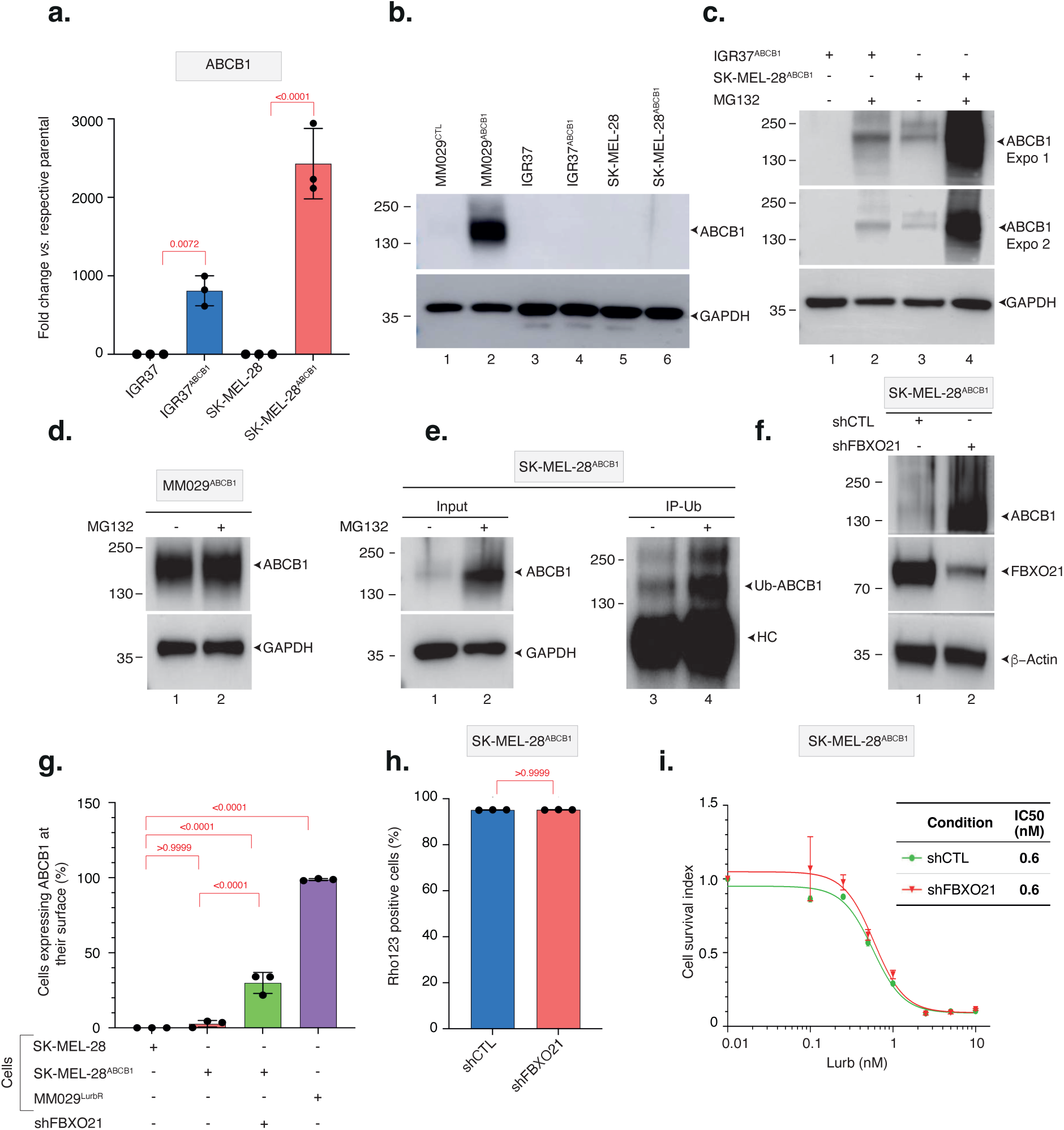
ABCB1 is degraded in differentiated melanoma cells through FBXO21. a. RT-qPCR analysis for ABCB1 in IGR37 and SK-MEL-28 cells transduced with ABCB1-expressing lentivirus (IGR37^ABCB1^ and SK-MEL-28^ABCB1^) versus control cells. Expression is 18S-normalized. Data shown as mean ± SD of three biological replicates; P-values were calculated via one-way ANOVA with Dunnett’s multiple comparisons test. b. Immunoblot for ABCB1 and GAPDH in the indicated cells. Molecular weights (kDa) are shown. Source data are available. c. IGR37^ABCB1^ and SK-MEL-28^ABCB1^ cells were treated with MG132 (1 µM, 24 h) and protein extracts were immunoblotted for ABCB1 and GAPDH. Molecular weights (kDa) are shown. Source data are available. d. MM029^ABCB1^ cells were treated with MG132 (1 µM, 24 h) and protein extracts were immunoblotted for ABCB1 and GAPDH. Molecular weights (kDa) are shown. Source data are available. e. Protein extracts from SK-MEL-28^ABCB1^ cells treated with DMSO or MG132 (1 µM, 24 h) were immunoprecipitated with anti-ubiquitin (IP: Ubiquitin), resolved by SDS-PAGE, and blotted with anti-ABCB1 antibody. Source data are available. f. Protein extracts from SK-MEL-28^ABCB1^ cells transduced with lentivirus expressing shRNA targeting FBXO21 (SK-MEL-28^ABCB1^-shFBXO21) or a non-targeting control were immunoblotted for the indicated proteins. Molecular weights (kDa) are shown. Source data are available. g. Surface ABCB1 was assessed in SK-MEL-28, SK-MEL-28^ABCB1^, SK-MEL-28^ABCB1^-shFBXO21, and MM029^LurbR^ cells by flow cytometry using the UIC2 antibody. Data represent mean ± SD of three biological replicates; P-values were calculated via one-way ANOVA with Dunnett’s multiple comparisons test. h. SK-MEL-28^ABCB1^-shFBXO21 cells or non-targeting controls were stained with Rhodamine 123 and efflux was quantified by flow cytometry. Reduced Rhodamine 123 signal corresponds to higher efflux capacity. Data represent mean ± SD of three biological replicates; P-values were calculated via unpaired *t*-test. i. Dose–response curves for SK-MEL-28^ABCB1^-shFBXO21 cells or non-targeting controls, treated with increasing concentrations of lurbinectedin for 72 h. Viability is shown relative to DMSO-treated controls; IC_50_ values are indicated. Data represent mean ± SD of three biological replicates.

Several E3 ubiquitin ligases, including FBXO21, have been reported to mediate ABCB1 degradation in various cancer models (Ravindranath et al., 2015). Strikingly, FBXO21 knockdown increased ABCB1 protein levels in SK-MEL-28^ABCB1^ cells (**Figure 7f and Supplemental Figure 5a**) and increased membrane-anchored ABCB1 levels (**Figure 7g**), implicating FBXO21 as a mediator of ABCB1 degradation in melanocytic melanoma cells. However, despite increased ABCB1 protein levels following FBXO21 silencing, we observed no corresponding increase in efflux activity (**Figure 7h**) or drug resistance (**Figure 7i**, **Supplemental Table 1**), suggesting that additional defects in ABCB1 regulation or maturation constrain its functional activity in differentiated cells. We further observed that FBXO21 was expressed across both melanoma states, with only modestly higher protein levels in differentiated/melanocytic cells (**Supplemental Figures 5b-c**). Similarly, mRNA levels of other E3 ubiquitin ligases and ubiquitin-conjugating enzymes reported to target ABCB1 showed no consistent enrichment in differentiated cells (**Supplemental Figure 5d**). Thus, variations in these ubiquitination factors were unlikely to explain the selective degradation of ABCB1 in melanocytic cells or its stabilization in mesenchymal-like cells, pointing instead to state-specific ABCB1-stabilizing factors. Interestingly, the stemness-associated surface marker CD44 has been reported to protect ABCB1 from FBXO21-mediated ubiquitination and degradation in other contexts (Ravindranath et al., 2015; Chen et al., 2018). In line with this, we found CD44 expression restricted to undifferentiated/mesenchymal-like melanoma cells (**Supplemental Figures 5b and 5e-f**), suggesting a role in ABCB1 stabilization. siRNA-mediated knockdown of CD44, combined with cycloheximide treatment to block de novo protein synthesis, markedly accelerated ABCB1 depletion relative to controls, consistent with enhanced protein degradation (**Supplemental Figures 5g-h**).

Together, these results show that ABCB1 expression is inhibited by FBXO21-mediated ubiquitination and degradation in differentiated/melanocytic melanoma cells and suggest stabilizing mechanisms in undifferentiated/mesenchymal-like cells.

### AP-1/TEAD-driven CD44 and PIM1 expression stabilizes ABCB1 in mesenchymal-like melanoma cells

To identify potential additional modulators of ABCB1 stability and functionality, we compared the expression of other known ABCB1 stabilizers between differentiated/melanocytic and undifferentiated/mesenchymal-like melanoma cells (**Supplemental Figure 6a**). This analysis revealed that the kinase PIM1, previously shown to protect ABCB1 from proteasomal degradation and promote its maturation (Xie et al., 2010; Natarajan et al., 2013), was likewise overexpressed in undifferentiated/mesenchymal-like cells (**Supplemental Figures 6a–d**). Notably, both CD44 and PIM1 were found to be components of the AP-1/TEAD-dependent mesenchymal melanoma transcriptional signature, the gene regulatory network underlying the undifferentiated cell state (Wouters et al., 2020) (**Supplemental Figure 6e**). Single-cell RNA-seq data analysis confirmed that among 9 analyzed MM cell cultures, the MM029 cells harboured the strongest expression of both CD44 and PIM1 (**Supplemental Figures 6f-h**) (Wouters et al., 2020).

To functionally validate the contributions of CD44 and PIM1 to drug transport–dependent resistance, we perturbed each factor in MM029^ABCB1^ cells. siRNA-mediated knockdown of CD44 or pharmacological inhibition of PIM1 with the selective inhibitor SGI-1776 (PIM1i) (Chen et al., 2009; Bellon and Nicot, 2023; Chen et al., 2024) significantly reduced efflux capacity (**Figures 8a–b**) and in the case of CD44 knockdown, resulted in reduced membrane-anchored ABCB1 (**Figure 8c**). Loss-of-function of both CD44 and PIM1 partially resensitized MM029^ABCB1^ cells to lurbinectedin (**Figure 8d**, **Supplemental Table 1**). Notably, an even more pronounced effect was observed in MM029^LurbR^ cells, where PIM1i largely restored lurbinectedin sensitivity (**Figure 8e**, **Supplemental Table 1**). This was evidenced by restored drug-DNA binding (**Figure 8f**), transcriptional inhibition of oncogenes (**Figure 8g**) and DNA damage (**Figure 8h)** after PIM1i and ecteinascidin co-treatments. Similarly, PIM1i significantly resensitized LoVo^DoxoR^ cells to synthetic ecteinascidins (**Figure 8i**, **Supplemental Table 1**).

**Figure 8:**
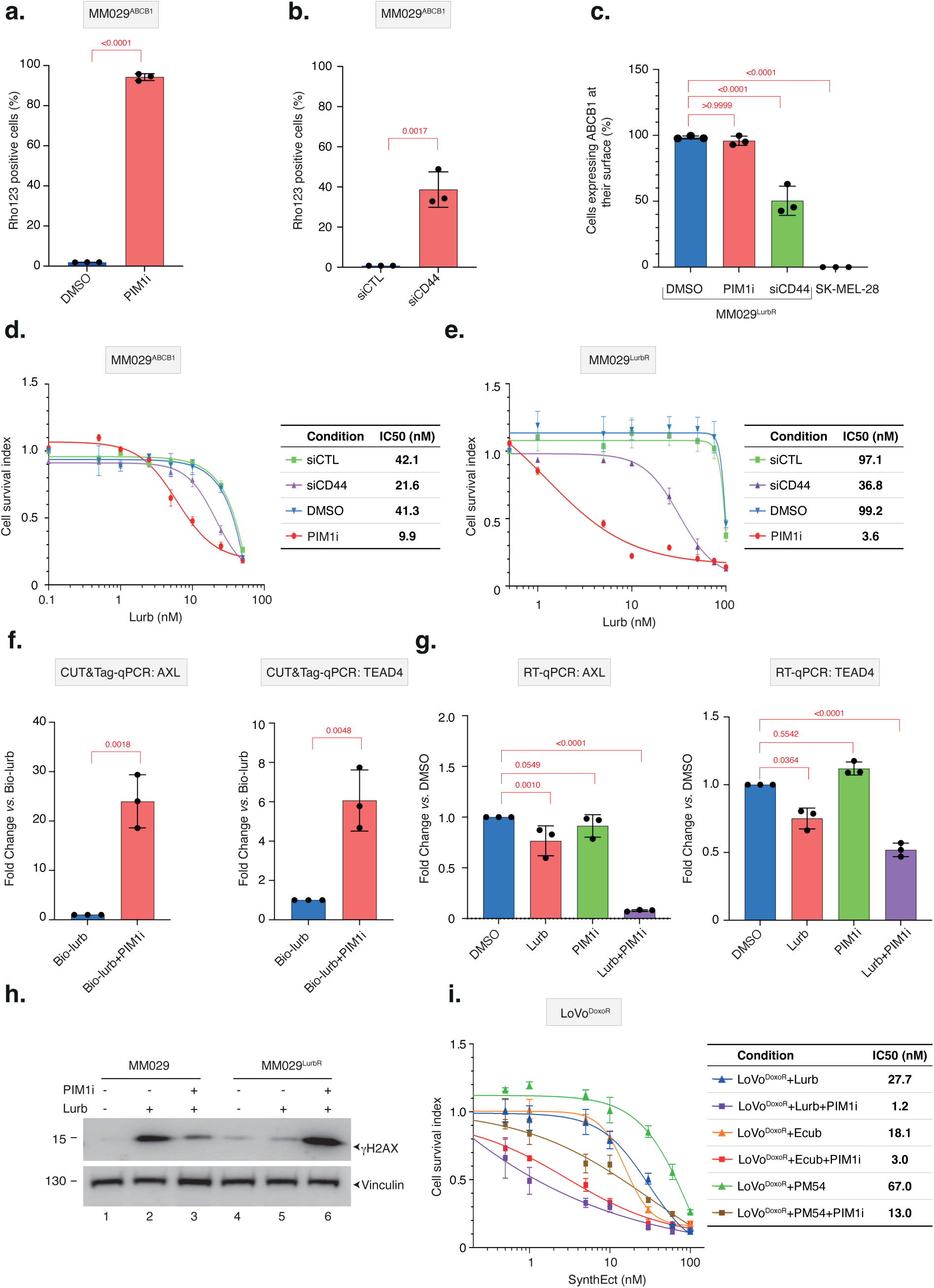
CD44 and PIM1 maintain functional ABCB1 and ecteinascidin resistance in undifferentiated melanoma cells. a. MM029^ABCB1^ cells were treated with the PIM1 inhibitor SGI-1776 (PIM1i; 5 µM, 24 h) before Rhodamine 123 staining and efflux quantification by flow cytometry. Reduced Rhodamine 123 signal corresponds to higher efflux capacity. Data represent mean ± SD of three biological replicates; P-values were calculated via unpaired *t*-test. b. MM029^ABCB1^ cells were transfected with siCTL or siCD44 (48 h) before Rhodamine 123 staining and efflux quantification by flow cytometry. Data represent mean ± SD of three biological replicates; P-values were calculated via unpaired *t*-test. c. Surface ABCB1 was assessed by flow cytometry using the UIC2 antibody in MM029^LurbR^ cells treated with DMSO, PIM1i (5 µM, 24 h), or siCD44 (48 h), and in SK-MEL-28 cells. Data represent mean ± SD of three biological replicates; P-values were calculated via one-way ANOVA with Dunnett’s multiple comparisons test (vs. MM029^LurbR^ DMSO). d. Dose–response curves for MM029^ABCB1^ cells treated with increasing concentrations of lurbinectedin ± DMSO, PIM1i (5 µM, 24 h), siCTL or siCD44 (48 h). Viability is shown relative to DMSO-treated controls; IC_50_ values are indicated. Data represent mean ± SD of three biological replicates. e. Dose–response curves for MM029^LurbR^ cells treated with increasing concentrations of lurbinectedin ± DMSO, PIM1i (5 µM, 24 h), siCTL or siCD44 (48 h). Viability is shown relative to DMSO-treated controls; IC_50_ values are indicated. Data represent mean ± SD of three biological replicates. f. MM029^LurbR^ cells were incubated with biotinylated lurbinectedin (Bio-lurbinectedin; 30 nM, 6 h) ± PIM1i (5 µM, 48 h). Enrichment of Bio-lurbinectedin at previously identified drug-binding sites in the AXL and TEAD4 genes was assessed by CUT&Tag-qPCR. Data represent mean ± SD of three biological replicates; P-values were calculated via unpaired *t*-test. g. RT-qPCR analysis of *AXL* and *TEAD4* mRNA expression in MM029^LurbR^ cells treated with DMSO, lurbinectedin alone (10 nM, 24 h), PIM1i (5 µM, 48 h), or the combination of both (PIM1i 5 µM, 48 h + lurbinectedin 10 nM, 24 h). Data represent mean ± SD of three biological replicates; P-values were calculated via one-way ANOVA with Dunnett’s multiple comparisons test (vs. DMSO). h. Immunoblot of γH2AX and vinculin in MM029 and MM029^LurbR^ cells treated with DMSO, lurbinectedin (5 nM), or lurbinectedin + PIM1i (5 µM) for 24 h. Molecular weights (kDa) are shown. Source data are available. i. Dose–response curves for LoVo^DoxoR^ cells treated with increasing concentrations of lurbinectedin, ecubectedin, or PM54 ± PIM1i (5 µM) for 72 h. Viability is shown relative to DMSO-treated controls; IC_50_ values are indicated. Data represent mean ± SD of three biological replicates.

Considering the established role of AP-1/TEAD in enforcing the undifferentiated/mesenchymal-like melanoma state (Verfaillie et al., 2015; Comandante-Lou et al., 2022) and in regulating ABCB1 expression (**Figure 6h**), we next investigated whether they also influence CD44 and PIM1 expression. CUT&Tag profiling revealed strong JUN enrichment at the promoters of both *CD44* and *PIM1* (**Supplemental Figure 7a**), and pharmacological inhibition of AP-1 or TEADs led to marked downregulation of both factors in MM029 cells (**Supplemental Figure 7b**). As MITF is known to directly repress *JUN* and the wider AP-1/TEAD program (Riesenberg et al., 2015), we next checked whether downregulation of the melanocytic lineage master transcription factors could increase the expression of ABCB1 and its regulators. Both publicly available RNA-seq data (Laurette et al., 2015) and RT-qPCR assays showed significant upregulation of AP-1 factors after MITF and/or SOX10 knockdown in differentiated/melanocytic 501mel cells, in parallel with significantly increased ABCB1 and PIM1 expression (**Supplemental Figure 7c-d**).

Together, these findings delineate a transcriptionally controlled resistance axis in undifferentiated melanoma cells, wherein AP-1/TEAD activity sustains the expression of ABCB1 and its stabilizing factors, including CD44 and PIM1. Our results suggest that this axis protects ABCB1 from proteasomal degradation, thereby enabling functional drug efflux and resistance to ecteinascidins.

## Discussion

Here, we describe a unique cellular model of acquired resistance to synthetic ecteinascidins, generated by chronic exposure of an undifferentiated melanoma cell line. In these models, ABCB1 overexpression consistently emerged as the dominant, recurrent resistance mechanism. To our knowledge, molecular mechanisms of acquired resistance to this drug class have not been defined previously, likely reflecting both the recent clinical approval of lurbinectedin for SCLC and the difficulty of establishing ecteinascidin-resistant models *in vitro*. Despite repeated attempts, we were unable to derive resistant lines from SCLC or colorectal cancer models or from most melanoma lines tested, indicating a pronounced cell-state specificity of this phenomenon. Resistant cells arose exclusively from MM029 melanoma cells, which display a highly mesenchymal-like, undifferentiated phenotype and uniquely exhibit detectable baseline ABCB1 expression in the absence of drug pressure. The undifferentiated state was necessary but not in itself sufficient: enforced ABCB1 conferred resistance in a second mesenchymal-like line (MM099) that had not become resistant under selection, suggesting that cell state determines whether functional ABCB1 can be sustained, whereas the pre-existing pool of ABCB1-expressing cells in MM029 might favor its acquisition under drug pressure. Stable resistance through further ABCB1 upregulation thus appears restricted to transcriptionally primed cells that combine an undifferentiated, plastic state with baseline efflux capacity. Beyond these selected cell lines, enforced ABCB1 expression alone was sufficient to confer resistance *in vitro* in permissive contexts able to maintain functional ABCB1, including undifferentiated melanoma and SCLC cells. Testing this *in vivo* was constrained by the biology of these systems: melanocytic melanoma cells degrade ectopically expressed ABCB1, mesenchymal-like melanoma cells form tumours poorly, and ABCB1-overexpressing DMS53 xenografts grew slowly and lost transgene expression. We therefore used the colorectal carcinoma cell line LoVo, from which doxorubicin selection generated a stable, tumourigenic derivative overexpressing ABCB1. Synthetic ecteinascidins were markedly less effective against ABCB1-high LoVo^DoxoR^ xenografts than against parental tumours, consistent with ABCB1-mediated resistance. Strikingly, depletion of ABCB1 largely restored the sensitivity of LoVo^DoxoR^ cells to synthetic ecteinascidins while only partially reversing their resistance to doxorubicin. These findings demonstrate that resistance to doxorubicin and synthetic ecteinascidins can be at least partially mechanistically uncoupled and, importantly, that targeting a single drug efflux transporter may be sufficient to restore sensitivity to synthetic ecteinascidins in otherwise multidrug-resistant tumours.

Interestingly, the acquisition of resistance to synthetic ecteinascidins was accompanied by transcriptional reprogramming in which resistant cells reduced the expression of a subset of mesenchymal and NCSC markers, while remaining clearly undifferentiated (Rambow et al., 2018; Wouters et al., 2020). These mesenchymal programs are linked to poor response to immunotherapy (Hugo et al., 2016; Auslander et al., 2018), so their partial loss is predicted to render resistant cells less able to evade immune attack, consistent with the reduced TIDE scores observed in our resistant models. Such cell state trade-offs have been proposed as evolutionary constraints in therapy resistance, wherein acquisition of resistance to one treatment confers susceptibility to another (Shaffer et al., 2017; Rambow et al., 2019). This collateral vulnerability converges with an intrinsic property of the drug class itself. Lurbinectedin activates cytosolic DNA sensing and STING-dependent interferon signaling, remodels the tumour immune microenvironment and sensitizes tumours to PD-L1 blockade (Xie et al., 2019; Dumoulin et al., 2022; Chakraborty et al., 2024). This preclinical rationale has now been validated in patients: the Phase III IMforte study showed that adding lurbinectedin to atezolizumab as maintenance therapy significantly improved outcomes in patients with extensive-stage SCLC whose disease had not progressed after first-line induction with atezolizumab, carboplatin and etoposide (Paz-Ares et al., 2025), leading to FDA approval of this combination as first-line maintenance therapy. Checkpoint blockade may thus be beneficial both before and after resistance is acquired, though for distinct reasons: the drug first promotes an interferon-driven immune response, while the resistant state that emerges under sustained exposure may itself be less immune-evasive.

Mechanistically, we demonstrate that ABCB1 overexpression in resistant cells arises from a combination of focal genomic amplification and transcriptional activation by TEAD and AP-1 factors, both master regulators of melanoma cell state plasticity (Verfaillie et al., 2015; Rambow et al., 2019). Critically, AP-1 and TEAD directly drive ABCB1 transcription and, in parallel, sustain the expression of the ABCB1-stabilizing factors CD44 and PIM1, which protect ABCB1 from proteasomal degradation in mesenchymal-like melanoma cells. In contrast, differentiated/melanocytic melanoma cells, characterized by low AP-1/TEAD activity due to repression by lineage factors MITF and SOX10, fail to maintain CD44 and PIM1 expression and instead direct ABCB1 toward FBXO21-mediated ubiquitination and degradation (**Supplemental Figure 8**). Restoring ABCB1 protein in melanocytic cells by silencing FBXO21 did not restore efflux or drug resistance, suggesting that differentiation constrains this pathway at more than one step, plausibly including the glycosylation and maturation required for a functional transporter (Xie et al., 2010). These findings provide a mechanistic explanation for why resistance to ecteinascidins remains confined to specific cell states, and they reframe the role of dedifferentiation in resistance. Rather than simply generating a drug-tolerant state, our results suggest that dedifferentiation is a precondition for building a resistance mechanism that the differentiated state actively dismantles: ABCB1 cannot be sustained in a functional, membrane-resident form even when its expression is enforced. Because AP-1 and TEAD specify the undifferentiated state and, at the same time, build and protect the efflux machinery, the capacity to acquire this form of resistance seems embedded in cell identity itself.

CD44, PIM1, and FBXO21 have been previously implicated in regulating ABCB1 stability and trafficking in several cancer contexts (Xie et al., 2010; Natarajan et al., 2013; Ravindranath et al., 2015; Chen et al., 2018). Our study extends these observations by demonstrating their functional roles in melanoma and by integrating them into a unified resistance axis controlled by AP-1 and TEAD, thereby linking melanoma cell heterogeneity and dedifferentiation to drug efflux. In doing so, we define a multilayered mechanism integrating transcriptional and post-translational regulation that governs the cell state-dependent emergence of resistance, pointing to the therapeutic potential of targeting the AP-1/TEAD–CD44/PIM1–ABCB1 axis. While both CD44 and PIM1 act downstream of AP-1/TEAD to protect ABCB1 from degradation, our data raise the possibility that they do so through distinct mechanisms. CD44 knockdown selectively reduced membrane-associated ABCB1, consistent with a role in anchoring the transporter at the plasma membrane, potentially through the ERM–actin cytoskeleton network described in other contexts (Pokharel et al., 2016). By contrast, PIM1 inhibition impaired efflux activity without a comparable reduction in surface ABCB1 levels, suggesting a role distinct from membrane retention, potentially involving the transporter’s catalytic turnover or substrate-transport coupling.

Functionally, ABCB1 upregulation inhibited nuclear drug accumulation, impaired the binding of ecteinascidins to their genomic targets, and prevented the repression of oncogenes and the induction of DNA damage. ABCB1 inhibition, by siRNA or by clinically tested pharmacological inhibitors such as tariquidar and verapamil, restored drug sensitivity, genomic occupancy, and downstream cytotoxic effects. Although first-generation ABCB1 inhibitors were limited by toxicity, next-generation compounds with improved safety profiles are now advancing in preclinical and clinical development (Engle and Kumar, 2022; Moore et al., 2023). Pharmacological inhibition of PIM1 likewise reduced efflux and resensitized resistant cells. ABCB1-mediated resistance extended across multiple cancer types, and the reduced efficacy of synthetic ecteinascidins against ABCB1-high LoVo^DoxoR^ xenografts is consistent with the same mechanism operating *in vivo*. This consideration is reinforced by the growing use of lurbinectedin in the second-line setting, where tumours may already have been selected for ABCB1-mediated resistance by prior chemotherapy. Our observation that doxorubicin-resistant, ABCB1-overexpressing colorectal cells are cross-resistant to synthetic ecteinascidins indicates that such prior resistance could limit their efficacy from the outset, arguing that ABCB1 should be evaluated at baseline, before ecteinascidin treatment begins, rather than only at relapse.

Taken together, our findings define a resistance axis centered on the efflux pump ABCB1, constrained by cell state, and sufficient to abrogate the therapeutic effects of synthetic ecteinascidins. Beyond this specific axis, our results support a broader principle: the resistance mechanisms available to a tumour cell can be set by its differentiation state, because the regulatory programs that define cell identity also determine whether a given resistance effector can be expressed, stabilized, and rendered functional. We propose that cell identity may similarly gate access to efflux-based resistance for other ABCB1 substrates, and we further speculate that comparable cell-state constraints could extend to resistance mechanisms beyond drug efflux. These results provide a rationale for assessing ABCB1 status, potentially together with CD44 and other stemness-associated factors, as predictive biomarkers of drug response before ecteinascidin treatment. They also support therapeutic strategies aimed at ABCB1 itself, its regulators and stabilizers such as PIM1, and the cell state determinants AP-1 and TEAD, to overcome or prevent resistance. More broadly, beyond pharmacological inhibition of ABC transporters, rational chemical modification of next-generation synthetic ecteinascidins guided by recently resolved ecteinascidin–DNA adduct structures (Darrière et al., 2026) to evade efflux or exploit selective uptake may offer additional routes to durable responses. Combined with biomarker-driven patient stratification, these strategies could enhance the durability of response to chromatin-targeting therapeutics across a broad range of cancers.

## Material and methods

### Resource availability

#### Lead contact

Further information and requests for resources and reagents should be directed to and will be fulfilled by the Lead Contact, Frédéric Coin.

#### Extended resource table

An extended resource table with antibodies, oligonucleotide sequences, chemicals and reagents used in this work is provided in **Supplemental Table 3**.

### Ethics statement

All animal experimental procedures were reviewed and approved by an Internal Ethical Committee and by “O.H. Universidad Miguel Hernandez de Elche” and “O.H. Hospital General Universitario Gregorio Marañón”, and, finally, authorized by “Comunidad Autónoma de Madrid, CAM” (regional Institutional Animal Care and Use Committee), reference PROEX 042/16 and PROEX 285.7/23. All experimental procedures were performed in accordance with national and international laws and policies: Spanish directive RD 53/2013 and EU Directive 2010/63/EU. Animals were euthanized through the administration of an overdose of a general anaesthetic when their tumours reached ca. 1500 mm³ and/or severe necrosis was seen. Treatments which produced >20% lethality and/or 20% net body weight loss were considered toxic and stopped.

### Cell culture, generation of resistant cells, and drug treatments

Cells were cultured at 37 °C in a humidified atmosphere with 5% CO, and regularly tested for mycoplasma contamination. Patient-derived short-term melanoma cultures MM074, MM029, MM099, MM047 and MM011 were grown in HAM-F10 medium supplemented with 10% fetal calf serum (FCS), 25 mM HEPES, 5.2 mM GlutaMAX, and penicillin–streptomycin. Melanoma cell lines 501mel, SK-MEL-28 and IGR37 were maintained in RPMI 1640 medium without HEPES supplemented with 10% FCS and gentamicin, while IGR39 were cultured in RPMI 1640 without HEPES supplemented with 15% FCS and gentamicin. SK-MEL-5 were grown in DMEM, 1g/L glucose with 10% FCS and penicillin-streptomycin. The SCLC cell line DMS53 was cultured in Waymouth MB 752/1 medium supplemented with 10% FCS and gentamicin. The LoVo colorectal cancer cell line was cultured in DMEM medium without HEPES supplemented with 10% FCS, and gentamicin. Lentivirus-infected cells were selected in puromycin-containing medium. 501mel, IGR37 and IGR39 were provided by Dr. Colin Goding (University of Oxford, UK), SK-MEL-28 and SK-MEL-5 by Dr. Lionel Larue (Institut Curie, France), and DMS53 and LoVo were obtained from ATCC; MM074, MM029, MM099, MM011 and MM047 were provided by Dr. Ghanem Ghanem (Université Libre de Bruxelles). Ecteinascidin-resistant cells were maintained in the presence of 30 nM lurbinectedin, ecubectedin, or PM54 to ensure stable resistance. To generate resistant lines, differentiated melanocytic-like (SK-MEL-28, 501mel, MM074, IGR37) and undifferentiated mesenchymal-like (MM029, MM099) melanoma cells were chronically exposed to escalating doses of lurbinectedin, ecubectedin, or PM54, starting at one-third of the respective IC_50_ values. In most cases, cells were eliminated within 1–2 weeks; however, MM029 cells were treated continuously for over eight months, yielding stable, resistant populations proliferating at drug concentrations ≥10-fold higher than the initial IC_50_. The resistant LoVo^DoxoR^ cells were generated by PharmaMar S.A. by exposure to increasing doses of doxorubicin. Lurbinectedin (PM1183), ecubectedin, and PM54 were provided by PharmaMar S.A. Rhodamine 123, tariquidar, verapamil, veratramine, SR11302, MGH-CP1, MG132, SGI-1776, puromycin, cycloheximide and doxorubicin were purchased from MedChemExpress. Actinomycin D was purchased from Sigma-Aldrich.

### IC_50_ Determination and re-sensitization Assays

Cells were seeded at 5,000 cells per well in 96-well plates and treated with increasing concentrations of lurbinectedin, ecubectedin, or PM54. After 72 h, cell viability was assessed using PrestoBlue reagent according to the manufacturer’s instructions. Absorbance was measured using a CellInsight CX5 High-Content Screening Platform. IC_50_ values were calculated by nonlinear curve fitting using Prism 10 software.

For re-sensitization experiments, cells were transfected with siRNAs 48 h prior to ecteinascidin treatment. Combined treatments with ABCB1, AP-1/TEAD, or PIM inhibitors were performed concurrently with ecteinascidin exposure; the inhibitor concentrations used are indicated in the corresponding figure legends.

### siRNA Transfection

Cells were transfected with 25 nM siRNA using Lipofectamine™ RNAiMAX according to the manufacturer’s protocol. ON-TARGETplus SMARTpool siRNAs were used for gene silencing. Cells were harvested 48 h after transfection for subsequent analyses.

### Proliferation, Apoptosis and Senescence Assays

For proliferation and senescence analyses, 2 × 10r cells were seeded in 6-well plates and labeled with CellTrace™ reagent according to the manufacturer’s instructions. Cells were subsequently treated with ecteinascidins for 72 h. Following treatment, cells were stained with Annexin V-APC and C4,FDG following the manufacturer’s protocol. Fluorescence was acquired on a BD LSRFortessa™ flow cytometer and analyzed using FlowJo software.

### Rhodamine 123 Efflux Assays

For Rho123 efflux assays, 2 × 10r cells were seeded in 6-well plates and pre-treated with either inhibitors of ABCB1 for 4 h, inhibitor of PIM1 for 24 h or CD44-targeting siRNA for 48 h. Cells were then incubated with 1 µg/mL Rhodamine 123 in PBS for 90 minutes at 37 °C, washed twice with PBS (5 minutes per wash), and immediately analyzed by flow cytometry (BD LSRFortessa™). Rho123 fluorescence intensity was used as an inverse readout of ABCB1 activity, with high intracellular Rho123 indicating impaired efflux and low intracellular fluorescence reflecting active ABCB1-mediated efflux.

### Immunofluorescence assays

Cells grown on glass coverslips were rinsed with PBS and fixed in 4% paraformaldehyde for 15 min at room temperature. Following fixation, cells were permeabilized with 0.1% Triton X-100 in PBS and blocked with 5% BSA for 1 h. Primary antibodies were incubated overnight at 4 °C in blocking solution. The next day, cells were incubated with Alexa Fluor–conjugated secondary antibodies diluted in PBS containing 5% BSA for 1 h at room temperature. Nuclei were counterstained with DAPI. For γH2AX quantification, nuclei were segmented based on DAPI staining, and a custom Fiji macro was used to automatically measure the integrated fluorescence intensity of the γH2AX signal within each nucleus. For ABCB1 quantification, cell boundaries were manually defined using the α-tubulin signal as a reference in Fiji. The fluorescence intensity of ABCB1 was measured within the corresponding regions of interest (ROIs), and values were normalized to the cell area.

### Boyden Chamber Invasion Assay

For invasion assays, 2 × 10^5^ cells were seeded into Boyden chamber inserts (8 µm pore size) precoated with 4% Matrigel and overlaid with serum-free medium. Inserts were placed into 24-well plates containing complete growth medium as a chemoattractant. After 24 h, cells were fixed with 4% formaldehyde for 10 minutes, washed once with PBS, and stained with 0.2% crystal violet solution for 15 minutes. Inserts were subsequently washed twice with deionized water, air-dried, and imaged using an EVOS XL Core microscope. Images were analyzed using Fiji software (ImageJ) by quantifying the area occupied by the invading cells.

### RNA Extraction and RT-qPCR

Total RNA was extracted using the NucleoSpin RNA Plus kit following the manufacturer’s instructions. Complementary DNA (cDNA) was synthesized using LunaScript RT SuperMix. Quantitative PCR (qPCR) was performed using SYBR Green Master Mix on a LightCycler® 480 Instrument II. Primers were designed using Primer-BLAST (NCBI).

### Copy Number Assays

Copy number variations were assessed using qBiomarker Copy Number PCR Assays according to the manufacturer’s instructions. qPCR was performed to quantify gene copy number changes.

### Protein Extraction and Western Blotting

For whole-cell extracts, cells were rinsed once with cold PBS, pelleted, and resuspended in LSDB 0.5 M buffer (500 mM KCl, 50 mM Tris-HCl pH 7.9, 20% glycerol, 1% NP-40, 1 mM DTT, and protease inhibitor cocktail). Cells were lysed by three cycles of heat shock (immersion in liquid nitrogen followed by thawing in a 37 °C water bath). Lysates were centrifuged at 14,000 × g for 15 minutes at 4 °C to remove debris. Protein extraction using CHAPSO was also performed to gently solubilize ABCB1, aiming to improve signal intensity and clarity. Cells were first homogenized in twice its volume of a buffer containing 5 mM HEPES pH 7.4, 1 mM EDTA, 0.25 M sucrose, and protease inhibitor cocktail. The homogenate was then centrifuged at 1,000 × g for 5 minutes at 4 °C. After removing the supernatant, the pellet was re-homogenized in twice its volume of a buffer containing 25 mM HEPES, 150 mM NaCl, 2 mM EDTA, 1% CHAPSO and protease inhibitor cocktail. The extract was subsequently ultracentrifuged at 60,000 rpm for 1 h at 4 °C. Finally, the supernatant was collected.

Protein extracts were separated on 4%-12% Bis-Tris gradient gels using SDS–polyacrylamide gel electrophoresis (SDS–PAGE) and transferred to nitrocellulose membranes. Membranes were blocked in PBS containing 5% non-fat dry milk and 0.01% Tween-20, and incubated overnight at 4 °C with primary antibodies diluted in blocking solution. After washing, membranes were incubated for 1 h at room temperature with HRP-conjugated secondary antibodies. Protein bands were visualized using an enhanced chemiluminescence (ECL) detection system.

### Western blot band quantification

Band intensities were quantified using Fiji software and normalized to β-actin or β-tubulin signal from the same membrane. For each cell line, quantification was performed from n = 3 independent biological replicates. Statistical comparisons between differentiated (501mel, MM011, SK-MEL-28, SK-MEL-5, IGR37) and undifferentiated (MM047, MM099, IGR39, MM029) phenotypic groups were performed using Welch’s *t*-test.

### Generation of ABCB1 knockout cells

LoVo doxorubicin-resistant cells (LoVo^DoxoR^) were transduced with lentiCRISPR v2 encoding two sgRNAs directed against the 5’ end of the ABCB1 coding sequence, mixed in equal proportion, or with the same vector encoding a non-targeting sgRNA as a control. Transduced cells were selected with puromycin, and single cells were deposited by FACS to establish stable ABCB1-knockout and control cell lines. Knockout efficiency was confirmed by western blot.

### ABCB1 overexpression

MM029, MM099, IGR37, SK-MEL-28, and DMS53 cells stably overexpressing ABCB1 were generated by lentiviral transduction. Cells were transduced with a lentiviral vector encoding untagged ABCB1 under the control of a CMV promoter (MDR1-pLenti-CMV) in the presence of polybrene (8 µg/mL), followed by selection with 3 µg/mL puromycin. As a control, cells expressing mCherry were generated using pLenti-CMV-mCherry vectors under the same conditions.

### Lentiviral shRNA transduction

Lentiviral particles were generated in HEK293T cells by co-transfecting the pGFP-C-shLenti vector encoding shFBXO21 with packaging plasmids using a standard lipid-based transfection protocol. After 48 h, viral supernatants were harvested, filtered, and used to transduce SK-MEL-28^ABCB1^ cells. Following a 24 h incubation, the medium was replaced, and cells were selected with puromycin (3 µg/mL) for 7 days. The shRNA was expressed constitutively under the control of the U6 promoter. Transduction efficiency was assessed by GFP fluorescence.

### Surface ABCB1 detection by flow cytometry

2 × 10r cells were seeded in 6-well plates. Cells were rinsed with PBS and incubated at 37 °C with 5 mM EDTA in PBS for 10 minutes. Detached cells were subsequently incubated for 30 minutes at 37 °C in PBS containing Actinomycin D (5 µM) to induce conformational changes in ABCB1 that expose the UIC2-specific extracellular epitope. This was followed by incubation with the UIC2 antibody coupled to either APC or FITC at 37 °C for 2 h, before two PBS washes. DAPI was added to distinguish viable from non-viable cells. Cells were analyzed on a BD LSRFortessa^TM^ Flow cytometer. Data were analyzed with FlowJo software.

### CUT&Tag

Cells were treated with either DMSO or 30 nM biotinylated lurbinectedin (Bio-lurbinectedin) for 6 h. For co-treatment experiments, cells were pre-treated with 100 nM tariquidar for 90 min or with 5 µM SGI-1776 for 48 h prior to the addition of 30 nM Bio-lurbinectedin. CUT&Tag assays were performed using the CUT&Tag-IT Assay Kit according to the manufacturer’s protocol. Briefly, 5 × 10r cells per condition were harvested, washed twice with wash buffer, and bound to Concanavalin A–coated magnetic beads. Cells were then incubated overnight at 4 °C with primary antibodies (1:50 dilution). The following day, secondary antibodies were added at 1:100 dilution in digitonin buffer and incubated for 1 h at room temperature. Next, cells were incubated with CUT&Tag-IT Assembled pA-Tn5 Transposomes for 1 h at room temperature, followed by incubation in tagmentation buffer at 37 °C for 1 h. The reaction was stopped with EDTA and SDS, and proteins were digested with Proteinase K (10 mg/mL) at 55 °C for 1 h. DNA was purified and subsequently amplified by PCR. Amplified DNA was purified with two rounds of SPRI bead cleanup and eluted in nuclease-free water. DNA enrichment was quantified by qPCR, and fold enrichment was calculated relative to the DMSO control.

JUN CUT&Tag libraries were sequenced on an Illumina NextSeq 2000 sequencer as paired-end 50 base reads. Image analysis and base calling were performed using RTA version 4.12.2 and BCL Convert version 4.2.7. Reads were preprocessed in order to remove adapters. After this preprocessing step, reads shorter than 25 bases were discarded for further analysis. These preprocessing steps were performed using cutadapt version 1.18. Reads were mapped onto the hg38 assembly of Homo sapiens genome using bowtie2 version 2.2.6 (-phred33-- end-to-end--no-mixed--no-discordant-I 10-X 700--mm--very-sensitive). After alignment, reads were filtered using samtools view version 1.7 with the following parameters:-f 2-F 1804-q 10. Then duplicate reads were tagged using MarkDuplicates version 2.18.4 from Picard tool’s suite.

### Immunoprecipitation

1:1 mix of Magnetic Protein A/G beads was washed with PBS and incubated for 2 h at 4 °C with 5 µg of anti-ubiquitin antibody per sample. After two additional PBS washes, 30 µL of the antibody–Protein A/G complex was added to 500 µg of total protein lysate per sample and incubated overnight at 4 °C with gentle rotation. Twenty micrograms of lysate were kept aside as input. The beads were then washed twice with LSDB buffer (as described above) supplemented with 300 mM NaCl. Bound proteins were eluted in 1× Laemmli sample buffer by heating at 70 °C for 10 minutes and analyzed by SDS–PAGE and immunoblotting.

### Single cell analysis

Single-cell transcriptomic data were obtained from the public GEO database (GSE134432; Wouters et al., 2020) comprising ten human melanoma cell lines under basal conditions (A375, MM001, MM011, MM029, MM031, MM047, MM057, MM074, MM087, and MM099), generated on the 10x Genomics platform. Analysis was performed in Python (v3.12) using Scanpy (v1.12.1; Wolf et al., 2018). For subsequent analysis, only the nine patient derived MM cultures were considered. Count matrices were processed individually per cell line. Cells with fewer than 200 detected genes, more than 6,000 genes (potential doublets), or more than 15% mitochondrial transcripts (MT-prefixed genes) were excluded, and genes detected in fewer than 3 cells were removed. After quality control, 4,294 cells were retained in total. Raw counts were normalized (target_sum = 1×10^6^) and log1p-transformed independently within each cell line dataset, prior to concatenation, to avoid artifacts arising from the outer join of sparse matrices across cell lines. Highly variable genes were identified on the concatenated dataset using batch_key = “cell_line” (min_mean = 0.0125; max_mean = 3; min_disp = 0.5), followed by z-score scaling (max_value = 10). Principal component analysis was performed on highly variable genes (svd_solver = ‘arpack’), and a neighbourhood graph was built from the first 15 principal components (n_neighbours = 10, n_pcs = 15) for UMAP embedding and Leiden clustering (resolution = 0.5).

Expression of ABCB1, PIM1, and CD44 was visualized on the UMAP embedding using log1p values obtained prior to scaling. Cells with null expression were shown in gray; positive cells were coloured using a YlOrRd palette, capped at the 99th percentile of positive cells across the entire dataset to limit the influence of extreme values, and plotted in order of increasing intensity for readability. Given the inherent sparsity of scRNA-seq data, a cell was considered positive for a given gene if it had at least one detected raw count for that gene after quality filtering. For each gene and cell line, the number and percentage of positive cells and the mean log1p expression among positive cells were calculated.

### RNA-seq library preparation, sequencing and analysis

Library preparation was performed at the GenomEast platform at the Institute of Genetics and Molecular and Cellular Biology using the RiboPOOL Kit Manual v1 + Modified TruSeq Stranded mRNA Reference Guide – PN 1000000040498. Total RNA-seq libraries were generated from 500 ng of total RNA extracted from two independent biological replicates per condition (n=2). Before cDNA synthesis, cytoplasmic and mitochondrial ribosomal RNA (rRNA) were removed using a biotin-streptavidin magnetic bead-based procedure with the riboPOOL kit targeting human ribosomal RNA according to the manufacturer’s instructions. Total RNA-seq libraries were then generated using the TruSeq Stranded mRNA Library Prep Kit and TruSeq RNA Single Indexes Kits A and B, omitting the poly-A selection step and starting from the fragmentation step. Briefly, following clean-up by ethanol precipitation, the depleted RNA was fragmented into small pieces using divalent cations at 94 °C for 8 minutes. Cleaved RNA fragments were then copied into first-strand cDNA using reverse transcriptase and random primers, followed by second-strand cDNA synthesis using DNA Polymerase I and RNase H. Strand specificity was achieved by replacing dTTP with dUTP during second-strand synthesis. The double-stranded cDNA fragments were blunted using T4 DNA polymerase, Klenow DNA polymerase, and T4 PNK. A single A-nucleotide was added to the 3’ ends of the blunt DNA fragments using a Klenow fragment (3’ to 5’ exo minus) enzyme. The cDNA fragments were ligated to double-stranded adapters using T4 DNA Ligase. The ligated products were enriched by PCR amplification (30 s at 98 °C; [10 s at 98 °C, 30 s at 60 °C, 30 s at 72 °C] ×12 cycles; 5 min at 72 °C). Surplus PCR primers were further removed by purification using AMPure XP beads, and the final cDNA libraries were checked for quality and quantified using capillary electrophoresis. Libraries were sequenced on an Illumina HiSeq 4000 sequencer as single-read 50 base reads. Image analysis and base calling were performed using RTA version 2.7.7 and bcl2fastq version 2.20.0.422.

Reads were preprocessed to remove adapter and low-quality sequences (Phred quality score below 20). After this preprocessing, reads shorter than 40 bases were discarded for further analysis. These preprocessing steps were performed using cutadapt version 1.10. Reads were mapped to rRNA sequences using bowtie version 2.2.8 and reads mapping to rRNA sequences were removed for further analysis. Reads were mapped onto the hg19 assembly of Homo sapiens genome using STAR version 2.5.3a. Gene expression quantification was performed from uniquely aligned reads using htseq-count version 0.6.1p1, with annotations from Ensembl version 75 and “union” mode. Only non-ambiguously assigned reads have been retained for further analyses. Read counts have been normalized across samples with the median-of-ratios method proposed by Anders and Huber (Anders and Huber, 2010) to make these counts comparable between samples. Comparisons of interest (n=2 biological replicates per condition) were performed using the Wald test for differential expression proposed by Love et al. (Love et al., 2014) and implemented in the Bioconductor package DESeq2 version 1.16.1. Genes with high Cook’s distance were filtered out and independent filtering based on the mean of normalized counts was performed. P-values were adjusted for multiple testing using the Benjamini and Hochberg method (Benjamini and Hochberg, 1995). Deregulated genes were defined as genes with log2(fold change) > 1 or < –1 and adjusted P-value < 0.05.

Volcano plots were generated using the Prism10 statistical software. Heatmaps were generated using Morpheus (https://software.broadinstitute.org/morpheus). Gene Ontology Analysis was performed using ShinyGO (Ge et al., 2020). Venn diagrams were generated using DeepVenn (https://www.deepvenn.com/). iRegulon analysis was performed using the iRegulon Cytoscape 3 plugin (Janky et al., 2014). TIDE analysis was performed using the TIDE website (http://tide.dfci.harvard.edu/).

### Analysis of published SCLC tumour transcriptomes

*ABCB1* expression in SCLC tumours was retrieved from the SCLC TumorMiner resource (https://discover.nci.nih.gov/SclcTumorMinerCDB/; Elloumi et al., 2026), which reports RNA-seq expression as log,(FPKM + 1) for 204 samples from 189 patients. Samples lacking prior-treatment annotation were excluded. Where more than one sample was available from the same patient, the median of that patient’s samples was used, giving one value per patient (n = 150 treatment-naive, 20 prior chemotherapy, 15 prior combination therapy). Because expression was non-normally distributed and variances were unequal across groups (Shapiro–Wilk and Brown–Forsythe P < 0.001), groups were compared by Kruskal–Wallis test with Dunn’s multiple comparisons test against the treatment-naive group. Prior treatment was confounded with cohort of origin in this dataset, all pre-treated samples deriving from the NCI cohort; the two independently collected treatment-naive cohorts did not differ from one another (P = 0.79).

### Statistics and reproducibility

Experimental data were plotted and analyzed using GraphPad Prism 10. Unless otherwise stated, data are presented as mean ± SD of three independent biological replicates, with the specific statistical test and sample size (*n*) for each experiment indicated in the corresponding figure legends. Pairwise comparisons between two groups were performed using an unpaired two-tailed Student’s *t*-test, or an unpaired two-tailed Welch’s *t*-test when comparing protein levels between differentiated and undifferentiated melanoma cell lines. Comparisons between multiple conditions and a reference condition (parental cells, DMSO-treated, or non-targeting controls) were performed using one-way ANOVA with Dunnett’s multiple comparisons test, whereas two-factor comparisons were analyzed using two-way ANOVA with Šídák’s multiple comparisons test. For *in vivo* xenograft experiments (*n* = 8 mice per group), antitumour efficacy in treated versus placebo groups was evaluated using a two-tailed Mann–Whitney *U* test. For bulk RNA-seq (*n* = 2 independent biological replicates per condition), differential expression was assessed using the Wald test implemented in DESeq2 with Benjamini–Hochberg adjustment for multiple testing, and genes with |log,(fold change)| > 1 and adjusted *P* < 0.05 were considered significantly deregulated. For published SCLC tumour transcriptomes, normality and homogeneity of variance were assessed using the Shapiro–Wilk and Brown–Forsythe tests, followed by the Kruskal–Wallis test with Dunn’s multiple comparisons test against the treatment-naive group. Differences were considered statistically significant at *P* < 0.05, and exact *P*-values are reported in the figures. All *in vitro* experiments were repeated independently at least three times unless otherwise indicated.

### Animal studies

*In vivo* experiments were performed at PharmaMar S.A. in accordance with the institutional and regulatory approvals detailed in the Ethics statement. Suspensions of human colorectal cancer cells (LoVo or LoVo^DoxoR^; 5 × 10^6^ cells in PBS/Matrigel, 1:1) were implanted subcutaneously into the right flank of 4- to 6-week-old female NSG mice. NSG mice were selected for their severe immunodeficiency, which enables consistent engraftment and growth of both parental and drug-resistant human tumour xenografts; only female mice were used in accordance with established xenograft protocols for these models.

Once tumours became palpable, diameters were measured 2–3 times per week using callipers, and tumour volume was estimated using the equation (*a* × *b*^2^)/2, where *a* and *b* denote the longest and shortest diameters, respectively. When tumours reached approximately 150 mm³, mice were randomized into treatment groups (*n* = 8 per group) and received weekly intravenous (tail-vein) injections on days 0, 7, and 14 of placebo (saline solution), lurbinectedin (0.18 mg/kg), PM54 (1.2 mg/kg), or vinorelbine (16 mg/kg). Tumour volume and body weight were recorded 2–3 times per week from the first day of treatment (day 0), and the mean tumour volume (± SEM) was calculated for each measurement day. Treatment tolerability was assessed by monitoring body weight changes, clinical signs of systemic toxicity, and local reactions at the injection site. In accordance with animal welfare regulations, animals were euthanized when tumours reached approximately 1,500 mm³ (maximum permissible diameter, 20 mm) or showed signs of severe necrosis. All animals were housed under specific pathogen-free (SPF) conditions on a 12 h light/dark cycle at a controlled room temperature of 22–25 °C and relative humidity of 55 ± 10%, with *ad libitum* access to food and water.

### Data availability

The publicly available datasets used in this study can be accessed from the Gene Expression Omnibus (GEO) or the European Genome-phenome Archive (EGA) under the following accession codes. RNA-seq after short-term drug exposure, Chem-mapping of Bio-lurbinectedin and Bio-PM54 binding sites, ATAC-seq and CUT&Tag (H3K27ac, RNAPII, BRD4) data from MM029 and 501mel cells; GSE256103. Melanoma cell-state signatures and resistance signatures, GSE65186, GSE78220, GSE116237, EGAD00001009291. Single-cell RNA-seq of ten melanoma cell cultures, GSE134432. RNA-seq after MITF and SOX10 knockdown in 501mel cells, GSE61966. Raw and processed RNA-seq and CUT&Tag data generated in this study have been deposited in the GEO under accession number GSE294646.

## Author contributions

Conceptualization: MC, FC Methodology: CM, MC, FC

Investigation: CM, MC, JO, MN, CCa, PC, MJG, PA, MLR, CCu

Analysis of data: CM, MC, AH, FC Funding acquisition: FC Supervision: MC, FC

Writing – original draft: MC, FC

Writing – review & editing: CM, MC, FC

## Acknowledgments

This study was supported by the Fondation pour la Recherche Médicale (Equipe FRM 2026-2029), the Institut National du Cancer (INCa) (INCa_18353), the grant ANR-10-LABX-0030-INRT, a French State fund managed by the Agence Nationale de la Recherche under the frame program Investissements d’Avenir ANR-10-IDEX-0002-02. This work of the Interdisciplinary Thematic Institute IMCBio+, as part of the ITI 2021-2028 program of the University of Strasbourg, CNRS and Inserm, was supported by IdEx Unistra (ANR-10-IDEX-0002), and by SFRI-STRAT’US project (ANR-20-SFRI-0012) and EUR IMCBio (ANR-17-EURE-0023) under the framework of the France 2030 Program. Sequencing was performed by the IGBMC GenomEast platform, a member of the “France Génomique” consortium (ANR-10-INBS-0009). We thank A. Maglott-Roth from the IGBMC phenotypic analysis and cell screening facility for help with the cell viability assays. We also thank the IGBMC PluriCell East, CytoEast, Light microscopy, and Molecular biology and virus platforms. CM is supported by the Ligue contre le Cancer. JO was supported by the Fondation ARC. CCa is supported by the Fondation pour la Recherche Médicale, grant number «ECO202406019123».

---

**Supplemental Figure 1:**
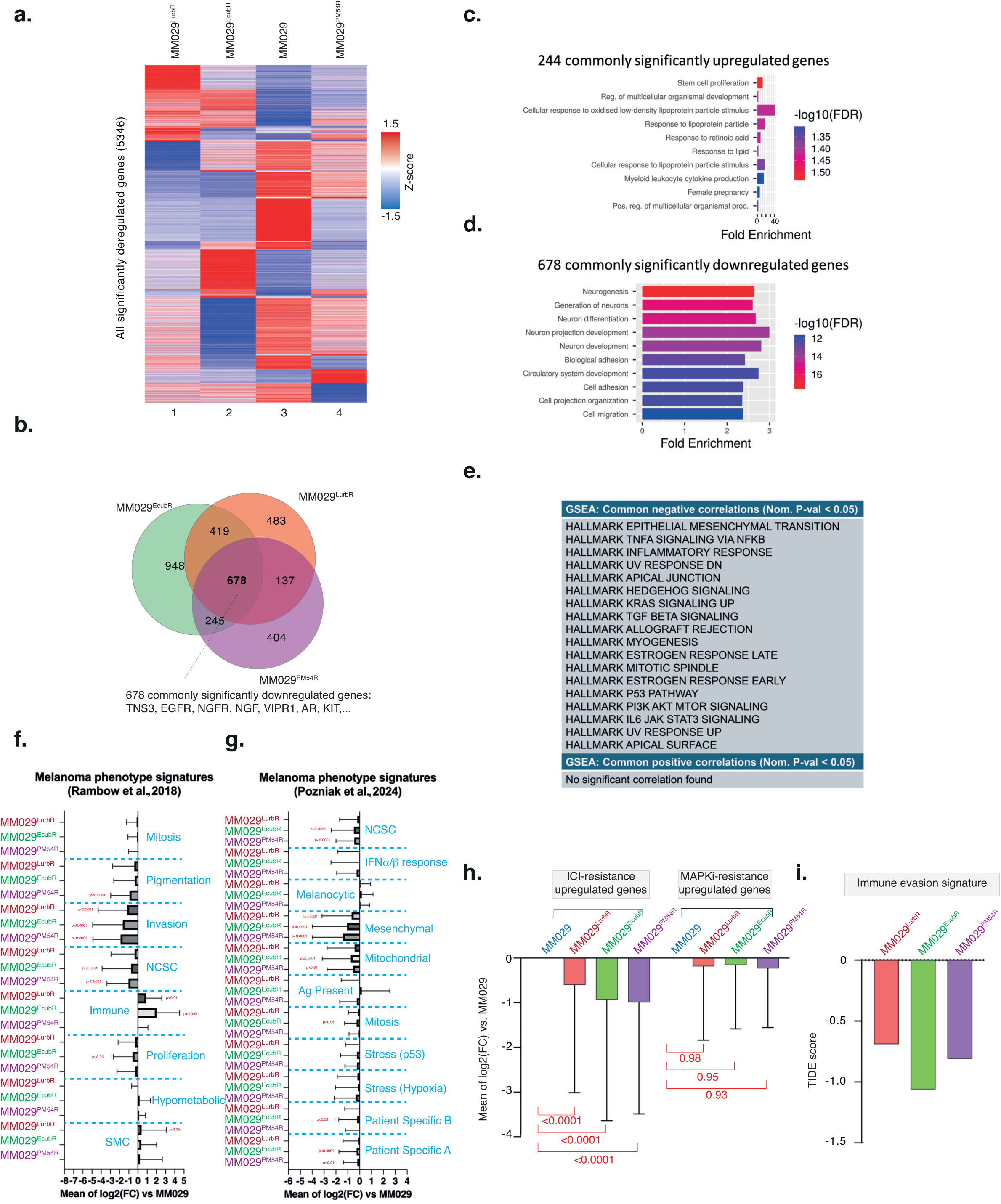
Resistant cells display decreased expression of mesenchymal and neural-crest melanoma signatures. a. Heatmap showing z-score–normalized expression of all significantly deregulated genes across resistant cell lines compared to MM029 cells. b. Venn diagram comparing significantly downregulated genes between MM029^LurbR^, MM029^EcubR^, and MM029^PM54R^ cells, as determined by RNA-seq. c-d. Gene Ontology analysis of the commonly upregulated (c) and downregulated (d) genes among MM029^LurbR^, MM029^EcubR^, and MM029^PM54R^ cells. d. Gene set enrichment analysis hallmarks commonly affected (significant negative or positive correlations) among MM029^LurbR^, MM029^EcubR^, and MM029^PM54R^ cells. f-g. Average log,(fold change) of melanoma cell-state signature genes, defined in Rambow et al. (2018) (f) and Pozniak et al. (2024) (g), in MM029^LurbR^, MM029^EcubR^, and MM029^PM54R^ cells versus MM029 cells. Error bars indicate mean ± SD across signature genes. P-values were determined by one-way ANOVA with Dunnett’s multiple comparisons test (vs. MM029). h. Average log,(fold change) of genes upregulated upon ICI resistance or upon MAPKi resistance, defined in Hugo et al. (2015, 2016), in MM029^LurbR^, MM029^EcubR^, and MM029^PM54R^ cells versus MM029 cells. Error bars indicate mean ± SD across signature genes. P-values were determined by one-way ANOVA with Dunnett’s multiple comparisons test (vs. MM029). i. TIDE prediction scores based on differentially expressed genes between MM029^LurbR^, MM029^EcubR^, and MM029^PM54R^ cells and MM029 cells. Lower TIDE scores predict reduced tumour immune dysfunction and exclusion and improved ICI response.

**Supplemental Figure 2:**
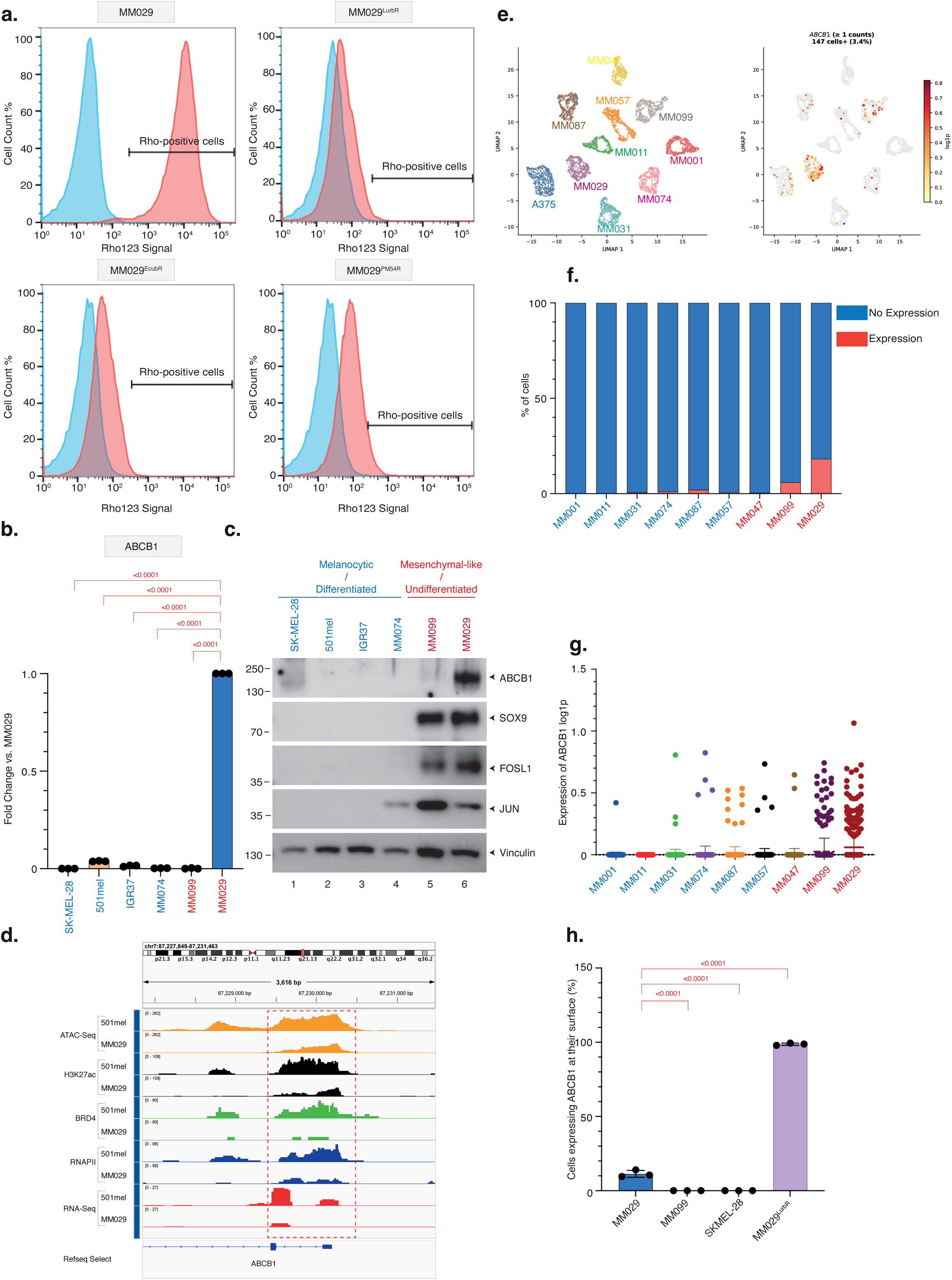
Undifferentiated MM029 cells display basal ABCB1 expression. a. Representative gating strategies for MM029, MM029^LurbR^, MM029^EcubR^, and MM029^PM54R^ cells treated with either DMSO or Rhodamine 123. b. RT-qPCR analysis for ABCB1 in the indicated melanoma cells. Expression normalized to 18S. Data represent mean ± SD of three biological replicates; P-values were calculated via one-way ANOVA with Dunnett’s multiple comparisons test (vs. MM029). c. Protein lysates of the indicated melanoma cells were immunoblotted for the indicated proteins. Molecular weights (kDa) are shown. Source data are available. d. Gene tracks of ATAC-seq, H3K27ac, BRD4, RNA polymerase II (RNAPII) occupancy, and RNA-seq signals at the ABCB1 promoter in differentiated 501mel and undifferentiated MM029 cells. Data from Cigrang et al. (2025). e. UMAP projection of single-cell RNA-seq data from 10 melanoma cell cultures (Wouters et al., 2020), coloured by log1p-normalized expression of ABCB1; the left panel shows the same projection coloured by culture of origin. The detection threshold, the number of positive cells and their percentage of the total are indicated above the panel; cells below threshold are shown in grey. f. Fraction of ABCB1-expressing cells in each patient-derived MM cell culture, from the single-cell RNA-seq shown in (e). Threshold is as in (e). g. ABCB1 expression levels in each patient-derived MM cell culture, from the single-cell RNA-seq in (e). h. Surface ABCB1 assessed by flow cytometry using the UIC2 antibody in MM029, MM099, SK-MEL-28, and MM029^LurbR^ cells. Data represent mean ± SD of three biological replicates; P-values were calculated via one-way ANOVA with Dunnett’s multiple comparisons test.

**Supplemental Figure 3:**
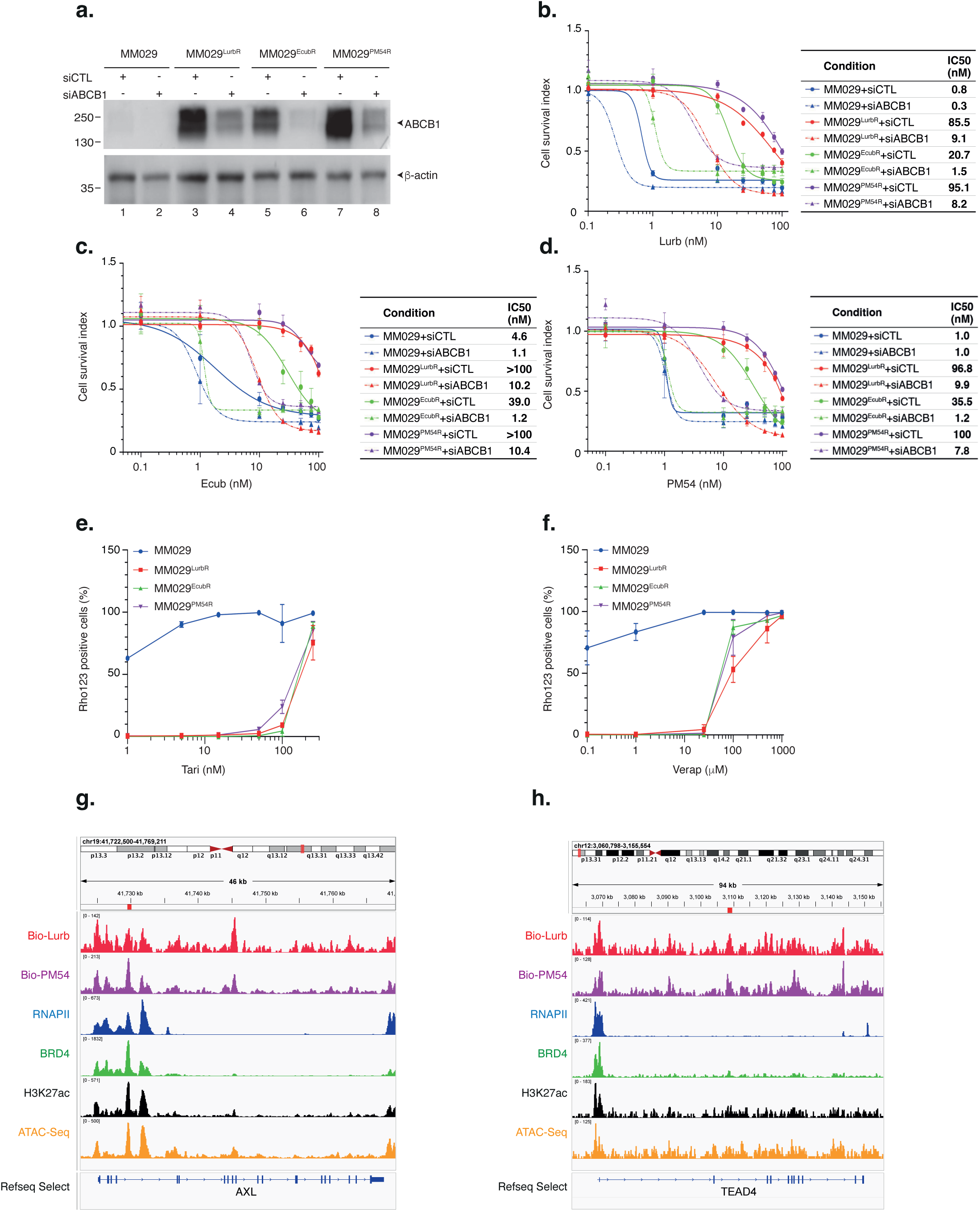
ABCB1 inhibition resensitizes resistant cells to synthetic ecteinascidins *in vitro*. a. Protein lysates from the indicated cells were immunoblotted for ABCB1 and β-actin after 48 h treatment with siCTL or siABCB1. Molecular weights (kDa) are shown. Source data are available. b-d. The indicated cells were treated with siCTL or siABCB1 for 48 h, then with increasing concentrations of lurbinectedin (b), ecubectedin (c), or PM54 (d) for 72 h. Viability is shown relative to DMSO-treated controls; IC_50_ values are indicated. Data represent mean ± SD of three biological replicates. e-f. The indicated cells were incubated with increasing concentrations of tariquidar (e) or verapamil (f) for 4 h before Rhodamine 123 efflux assays by flow cytometry. The percentage of Rhodamine 123-positive cells is indicated; cells positive for Rhodamine 123 display reduced efflux activity. g-h. Gene tracks showing relative enrichment of Bio-lurbinectedin, Bio-PM54, RNAPII, BRD4, H3K27ac, and ATAC-seq signal at the AXL (g) and TEAD4 (h) loci, as identified in Cigrang et al. (2025). The red square indicates the region targeted by primers for CUT&Tag-qPCR.

**Supplemental Figure 4:**
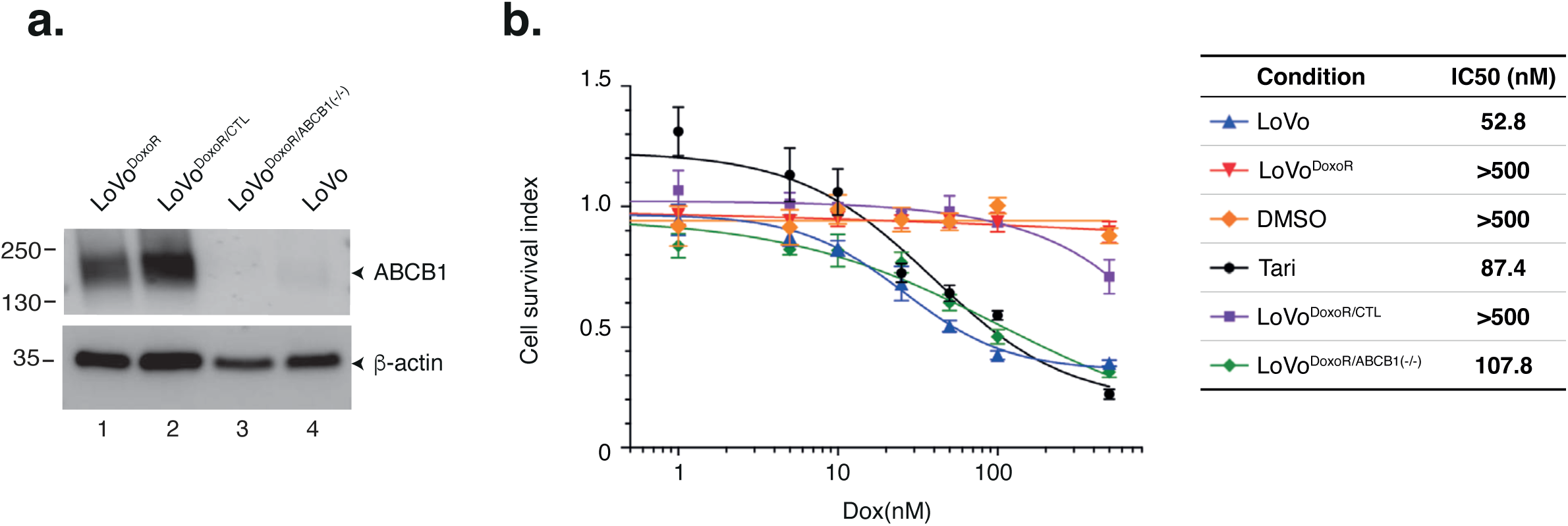
ABCB1 inhibition resensitizes LoVo^DoxoR^ cells to synthetic ecteinascidins, with partial restoration of doxorubicin sensitivity. a. Protein lysates from LoVo^DoxoR^ cells were immunoblotted for ABCB1 and β-actin after transduction with non-targeting or ABCB1-targeting sgRNA, alongside LoVo and LoVo^DoxoR^ controls. Molecular weights (kDa) are shown. Source data are available. b. Dose–response curves for LoVo^DoxoR^ cells treated for 72 h with increasing concentrations of doxorubicin, with or without tariquidar (100 nM), or following non-targeting versus ABCB1-targeting sgRNA transduction. Viability is shown relative to DMSO-treated controls; IC_50_ values are indicated. Data represent mean ± SD of three biological replicates.

**Supplemental Figure 5:**
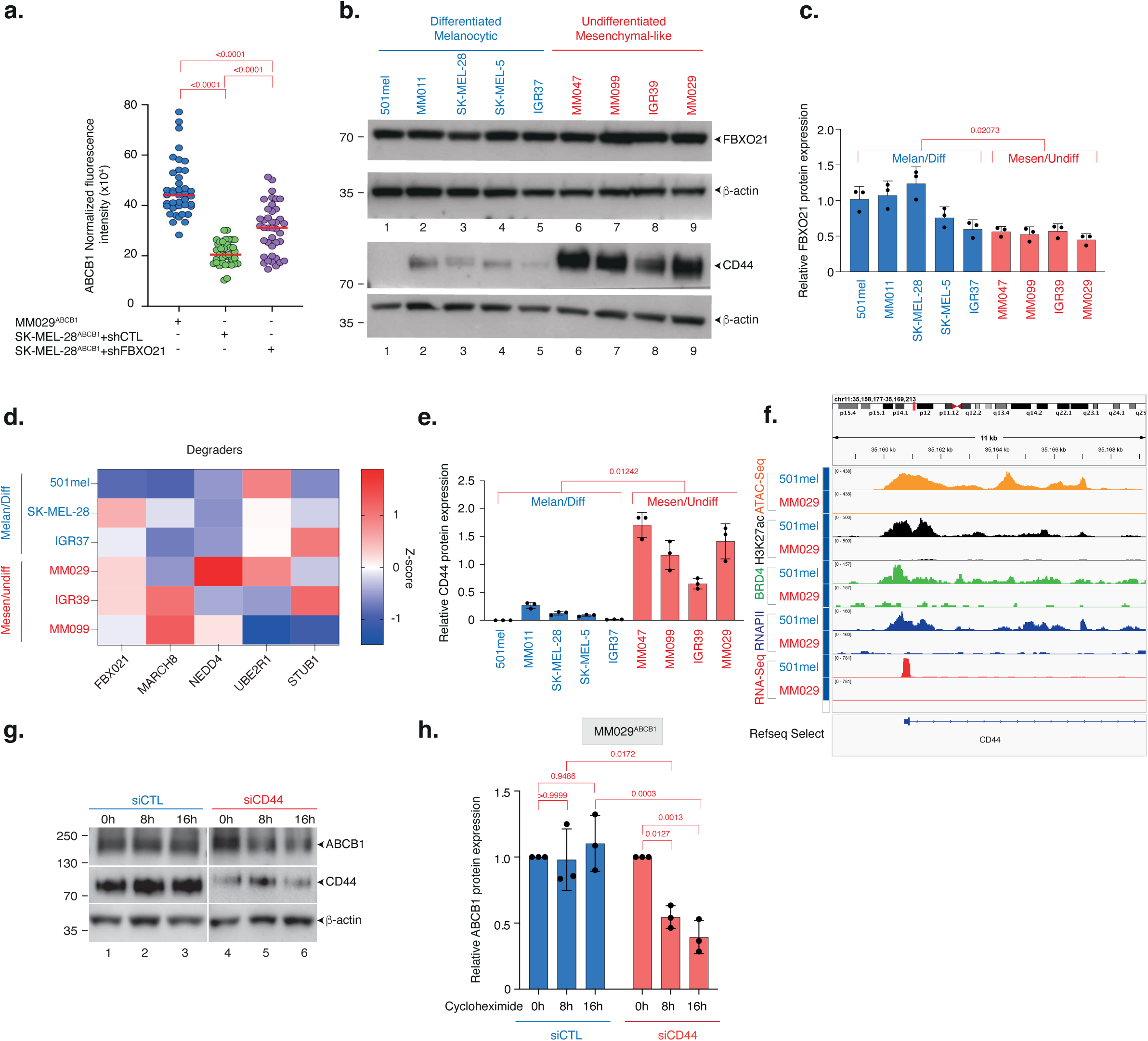
FBXO21 knockdown increases ABCB1 levels but is insufficient to confer resistance in differentiated melanoma cells. a. Quantification of ABCB1 fluorescence intensity; 40 cells per condition were analyzed across three biological replicates. Intensities within each region of interest were measured and normalized to cell area. Statistical analysis by one-way ANOVA with Dunnett’s multiple comparisons test. b. Protein lysates of the indicated differentiated and undifferentiated melanoma cell types were immunoblotted for CD44, FBXO21 and β-actin. Molecular weights (kDa) are shown. Source data are available. c. Relative FBXO21 protein levels from (b), quantified, normalized to β-actin, and presented as mean ± SD of three biological replicates. P-values were calculated via unpaired two-tailed Welch’s *t*-tests. d. RT-qPCR analysis of genes implicated in ABCB1 degradation across three differentiated and three undifferentiated melanoma cell lines. Expression values were normalized to 18S and visualized as a z-score heatmap. Data represent the mean of three biological replicates. e. Relative CD44 protein levels from (b), quantified, normalized to β-actin, and presented as mean ± SD of three biological replicates. P-values were calculated via unpaired two-tailed Welch’s *t*-tests. f. Gene tracks of ATAC-seq, H3K27ac, BRD4, RNAPII occupancy, and RNA-seq signals at the *CD44* promoter in differentiated 501mel and undifferentiated MM029 cells. Data from Cigrang et al. (2025). g. MM029^ABCB1^ cells were transfected with siCTL or siCD44 for 48 h, followed by cycloheximide treatment (100 µg/mL) for 0, 8, or 16 h. Protein extracts were immunoblotted for the indicated proteins. Molecular weights (kDa) are shown. Source data are available. h. Relative ABCB1 levels from (g), quantified, normalized to β-actin, and presented as mean ± SD of three biological replicates. P-values were calculated via two-way ANOVA with Šídák’s multiple comparisons test.

**Supplemental Figure 6:**
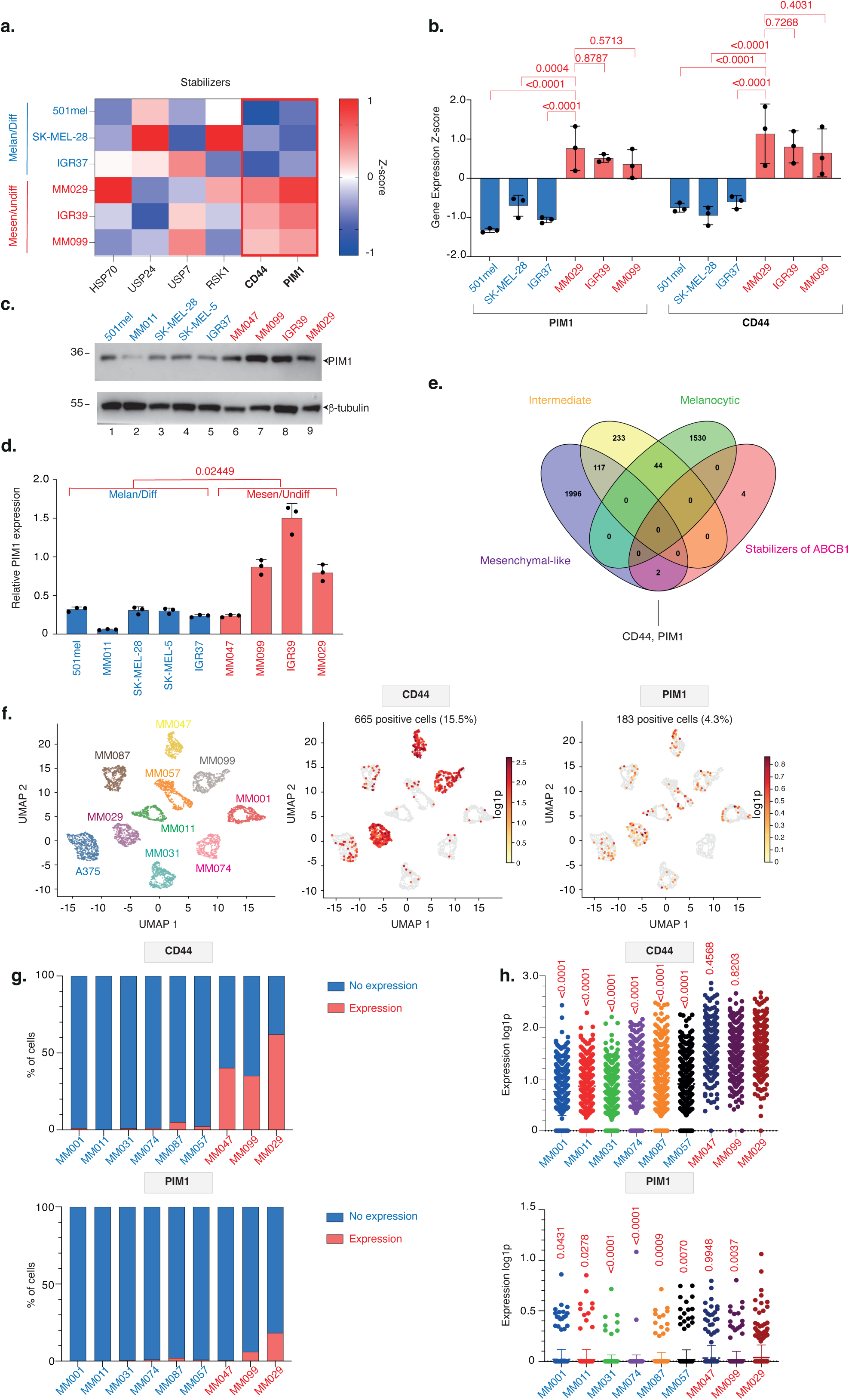
ABCB1 stabilizers CD44 and PIM1 are overexpressed in undifferentiated melanoma cells. a. RT-qPCR analysis of genes implicated in ABCB1 stabilization across three differentiated and three undifferentiated melanoma cell lines. Expression values were normalized to 18S and visualized as a z-score heatmap. Data represent the mean of three biological replicates. Highlighted genes are differentially expressed between cell states. b. Relative expression (z-scores) of CD44 and PIM1 from (a). Data represent mean ± SD of three biological replicates. P-values were calculated via one-way ANOVA with Dunnett’s multiple comparisons test (vs. MM029). c. Protein lysates of the indicated differentiated and undifferentiated melanoma cell types were immunoblotted for PIM1 and β-tubulin. Molecular weights (kDa) are shown. Source data are available. d. Relative protein levels from (c), quantified, normalized to β-tubulin, and presented as mean ± SD of three biological replicates. P-values were calculated via unpaired two-tailed Welch’s *t*-tests. e. Venn diagram showing the overlap between ABCB1 stabilizers from (a) and melanoma cell-state-associated gene signatures (Wouters et al., 2020). f. UMAP projection of single-cell RNA-seq data from 10 melanoma cell cultures (Wouters et al., 2020), coloured by log1p-normalized expression of CD44 (middle) and PIM1 (right); the left panel shows the same projection coloured by culture of origin. The detection threshold, the number of positive cells and their percentage of the total are indicated above each panel; cells below threshold are shown in grey. g. Fraction of CD44- and PIM1-expressing cells in each patient-derived MM cell culture, from the single-cell RNA-seq shown in (f). Thresholds are as in (f). h. CD44 and PIM1 expression levels in each patient-derived MM culture, from the single-cell RNA-seq shown in (f). P-values were calculated via one-way ANOVA with Dunnett’s multiple comparisons test (vs. MM029).

**Supplemental Figure 7:**
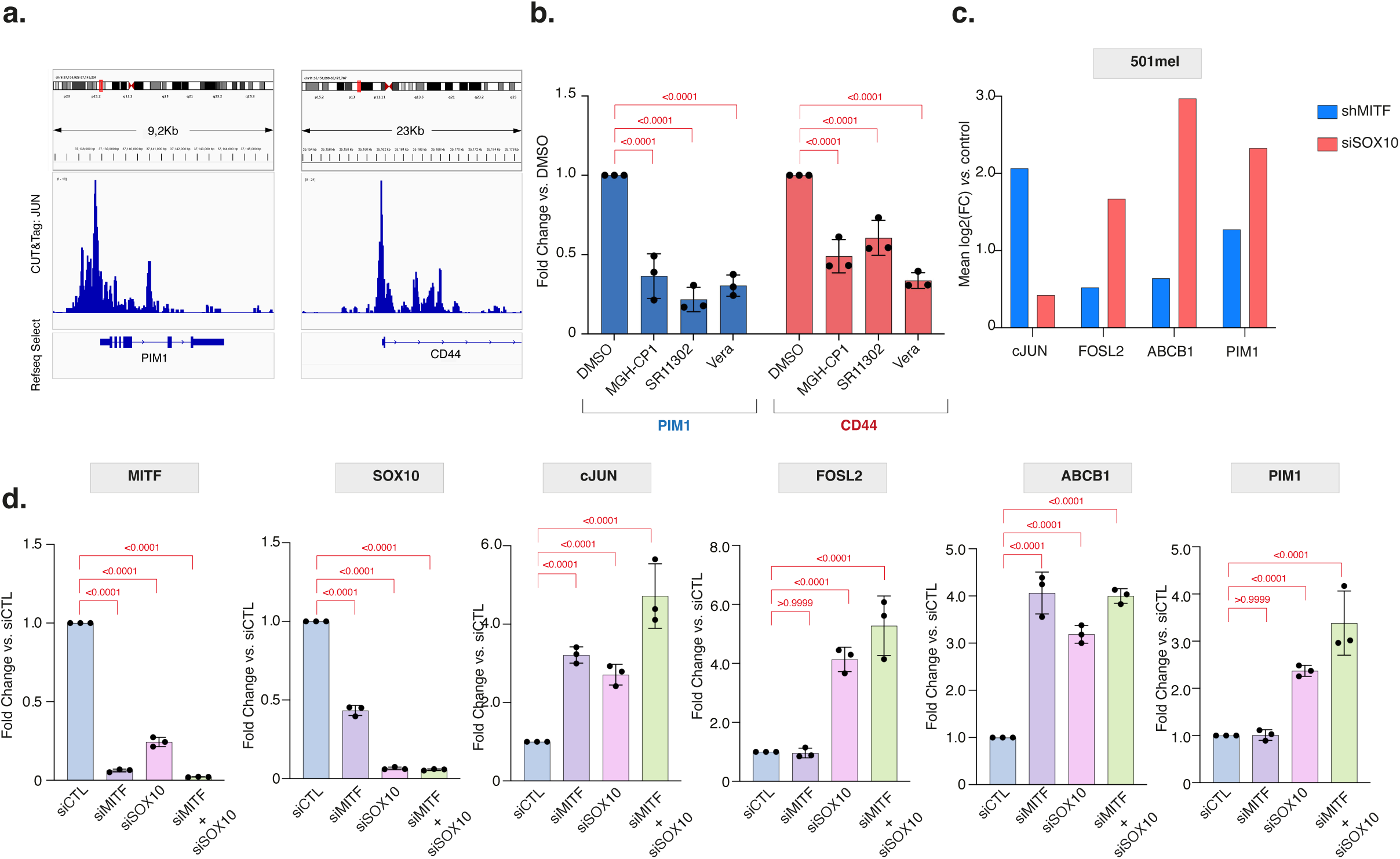
The AP-1/TEAD program drives expression of ABCB1 and its stabilizers. a. Gene tracks of JUN occupancy at the *CD44* and *PIM1* promoters in MM029 cells, as determined by CUT&Tag. b. RT-qPCR analysis for PIM1 and CD44 in MM029 cells treated for 24 h with either DMSO or inhibitors of AP-1 (10 µM SR11302, 5 µM veratramine) or TEAD (10 µM MGH-CP1). Expression values were normalized to 18S. Data represent mean ± SD of three biological replicates; P-values were calculated via one-way ANOVA with Dunnett’s multiple comparisons test (vs. DMSO). c. Mean log,(fold change) of cJUN, FOSL2, ABCB1, PIM1 in 501mel cells after MITF or SOX10 knockdown, from publicly available RNA-seq data (Laurette et al., 2015). d. RT-qPCR analysis for MITF, SOX10, cJUN, FOSL2, ABCB1, and PIM1 in differentiated 501mel cells transfected with siCTL, siMITF, siSOX10, or siMITF + siSOX10. Expression values were normalized to 18S. Data represent mean ± SD of three biological replicates; P-values were calculated via one-way ANOVA with Dunnett’s multiple comparisons test (vs. siCTL).

**Supplemental Figure 8:**
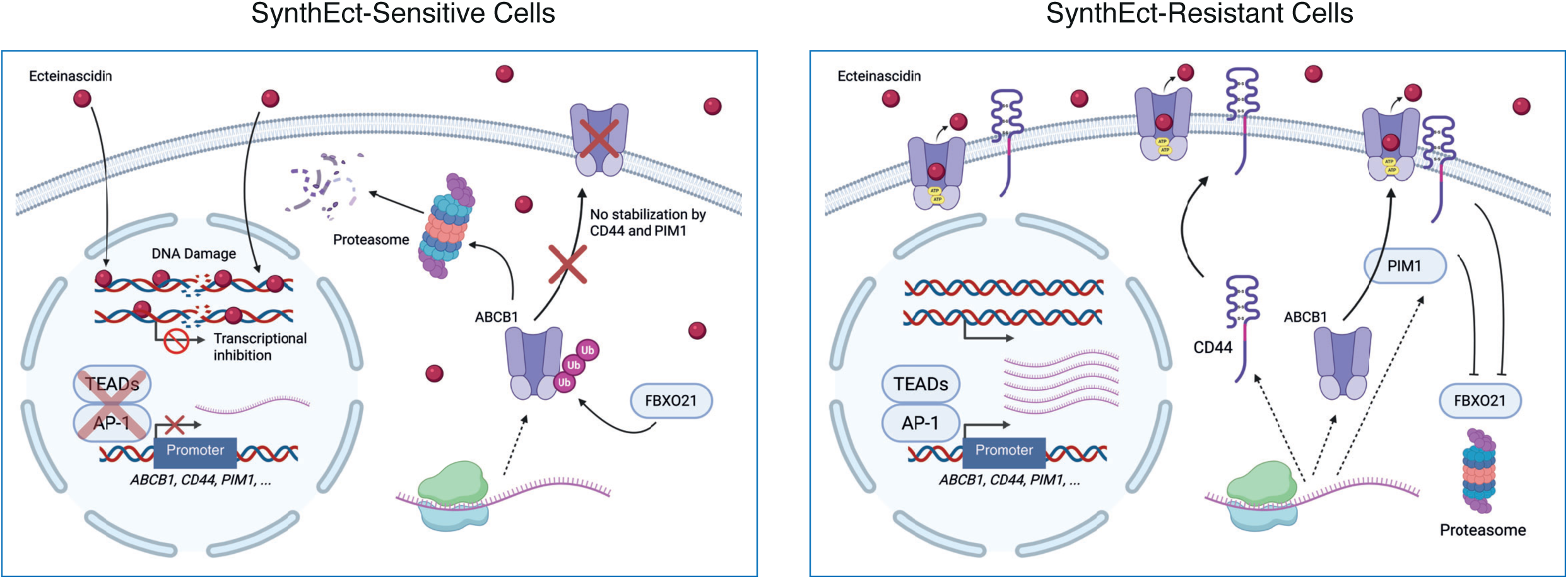
Working model of cell-state-dependent regulation of ABCB1- mediated drug resistance. Undifferentiated mesenchymal-like melanoma cells exhibit high AP-1/TEAD transcriptional activity, which drives expression of ABCB1 together with its stabilizers CD44 and PIM1, enabling functional drug efflux and the acquisition of resistance. Differentiated melanoma cells, characterized by low AP-1/TEAD activity and MITF-mediated repression, fail to produce functional ABCB1 owing to reduced transcription and FBXO21-mediated proteasomal degradation, the latter unopposed by CD44 and PIM1. In the absence of functional ABCB1, synthetic ecteinascidins accumulate in the nucleus, bind DNA, and induce transcriptional repression and DNA damage.

